# Innate reproductive immunity: Mating and microbes modulate sperm phagocytosis

**DOI:** 10.64898/2026.12.18.775310

**Authors:** Christoph-Rüdiger von Bredow, Yvette M. von Bredow, Martin Salzmann, Oskar-Apollo Wittwer, Gina Sophie Dittrich, Susanne Broschk, Klaus Reinhardt, Oliver Otti

## Abstract

Reproduction and immunity are essential components of life, tightly linked, and their interaction understudied. This notion is particularly true for the innate immune system, including how females discriminate during sexual reproduction between the two main sources of non-self: microbes and sperm, and how male seminal fluid components modulate the immune response. We present a system that allows us to disentangle innate and reproductive processes that in most animals are difficult to manipulate experimentally. During mating, female bed bugs receive sperm and seminal fluid, as well as microbes through a copulatory wound inflicted by the male. A uniquely evolved female organ, the mesospermalege (MSL), exerts reproductive and immune functions. It phagocytises sexually transmitted microbes while sparing enough sperm for offspring production. We combine an experimental approach with high-throughput flow cytometry and find that (1) MSL cells phagocytise Gram-negative bacteria, Gram-positive bacteria, and sperm both *in vivo* and *in vitro*; (2) individual MSL cells phagocytise multiple types of targets and are able to do so simultaneously, suggesting limited target selectivity; unexpectedly (3) bacteria introduced to MSL cells reduce sperm phagocytosis, (4) seminal fluid reduces the phagocytosis of both sperm and bacteria in the MSL, irrespective of the bacteria species used; (5) phagocytosis is dependent on the bacteria species introduced both in the presence and absence of immune modulation by seminal fluid, but (6) MSL cells prioritise bacterial over sperm clearance when both targets are present. Our results demonstrate that functional integration with reproduction exists for the innate immune system, that discriminatory, phagocytic processes in innate reproductive immunity take place and that both sexes contribute to variation in immunity that is likely relevant to disease prevention.

## Introduction

Immunity and reproduction are fundamental determinants of an individual’s survival and fitness, and, therefore, evolutionary success. Immunity and reproduction are tightly linked, making immunity an important fitness parameter and reproduction an important determinant of the immune system. The immune system maintains homeostasis by recognising and eliminating foreign material and altered self. In the context of reproduction, these processes are studied by the field of reproductive immunology that addresses three fundamental questions: maternal immune responses to embryos (Shaver, 2004), female immune responses to sperm (Clarke, 2009; Eisenbach, 2003; Schuberth *et al*., 2008; Wigby *et al*., 2019), and control of reproductive tract infection and inflammation via hormonal immune regulation (Hoffmann *et al*., 2023, Wira *et al*., 2015). With few exceptions (e.g. Rolff & Siva-Jothy 2002) these processes are studied in the adaptive immune system of vertebrates, which has two major disadvantages: i) At least two of the three major questions are fundamental in non-vertebrates and for reproduction, females of all internal fertilising species are exposed to non-self products, such as sperm, seminal fluid, and sexually transmitted microbes, ii) in vertebrates the innate immune system plays a fundamental role in each aspect.

Innate immune mechanisms of both invertebrates and vertebrates rely on recognition of evolutionarily conserved molecular patterns by germline-encoded pattern recognition receptors (PRRs), removal of non-self or altered self, and release of effectors that directly affect invading pathogens (Medzhitov and Janeway, 2000). Insects rely solely on this system, and upon infection, rapid cellular responses, constitutive antimicrobial agents, and enzymatic processes, supplemented by the subsequent *de novo* synthesis of antimicrobial peptides (AMPs) eliminate microbes (Haine *et al*., 2008). Small targets are phagocytised and large objects are encapsulated (Lavine and Strand, 2002) by specialised circulating haemocytes (Lavine and Strand, 2002; Ratcliffe and Rowley, 1974; Strand, 2008). Ingestion of bacteria and other foreign particles is initiated immediately upon first contact (Costa *et al*., 2004; Hillyer *et al*., 2003; von Bredow *et al*., 2022) and provides a fast immune response that eliminates the majority of invading microbes (Haine *et al.,* 2008).

In vertebrates, the innate immune system will play a significant role in all three above-mentioned aspects of reproduction-associated immune functions. For example, the early pathogen defence is orchestrated by the innate immune system, eliminating most pathogens before systemic infection occurs by physical barriers, humoral components such as antimicrobial peptides and complement, and cellular components such as phagocytes or cytotoxic immune cells (Riera Romo *et al*. 2016) – all of which occur in non-vertebrates.

As stated above, a central player in both vertebrate and invertebrate immunity is phagocytosis. In many animals, the direct contact between female immune cells and male gametes induces immune responses, including phagocytosis (reviewed in Morrow and Innocenti, 2012; Warr *et al*., 2026). Phagocytosis of damaged or low-fertility sperm, but not of functionally potent sperm, may prevent inflammation (Bedford, 1965; Eisenbach, 2003; Morrow and Innocenti, 2012). Successful reproduction depends on a precise regulation of the immune system: an overly strong response may damage sperm and so reduce fertilisation success, whereas immune suppression may reduce female health and tissue integrity. Successful reproduction also depends on the specificity of the immune recognition – a fundamental issue that innate reproductive immunity has to address. In other words, do immune responses directed towards sexually transmitted Gram-positive or Gram-negative bacteria, fungi or viruses also attack sperm or seminal fluid? And if so, are these immune responses equally directed to all sperm or just sperm of some phenotypes?

To address exactly these questions, we developed a novel experimental platform for investigating innate immune responses during reproduction where sperm and the immune system get in direct contact. In the common bed bug (*Cimex lectularius* L. 1758) males penetrate the female integument with a needle-like paramere and inject sperm and seminal fluid directly into the female’s haemocoel (Carayon, 1966; Reinhardt and Siva-Jothy, 2007; Reinhardt *et al.,* 2003, 2015). This causes tissue damage and introduces a diverse array of microbes (Bellinvia *et al.,* 2020a–c; Otti *et al.,* 2009, 2013; Reinhardt *et al.,* 2005). At the site of intromission, females possess a paragenital immune organ, the spermalege (Abraham, 1934; Hase, 1918; for *C. hemipterus*: Patton & Cragg 1913) that consists of an ectodermal funnel, the ectospermalege, and an underlying mesodermal tissue, the mesospermalege (MSL) (Carayon 1966; Klein and Kallenborn, 2000). The MSL receives the sperm, retains them for several hours and absorbs seminal fluid (Carayon, 1966). Within the first four hours, sperm bundles leave the MSL and migrate through the haemocoel before entering the oviduct where they fertilise the eggs (Carayon, 1966, Martens et al., 2026). In the MSL, unidentified cells take up and degrade a proportion of the sperm (Abraham, 1934) but whether this uptake selectively targets sperm with particular phenotypes (e.g., damaged sperm) remains unknown. The identity of these cells is also unresolved and whether they are specialised for clearing sperm, microbes, or both. Finally, MSL cells take up seminal fluid (Carayon, 1966; Klein and Kallenborn, 2000; Steigner, 2001). The seminal fluid is known to possess immune activity (Otti et al., 2009) but it is unknown how seminal fluid modulates the MSL’s immune response. Thus, for our study system, the MSL has a dual immune function: protecting against microbial invasion while regulating sperm passage. How this function is balanced by means of only innate responses is not clear for either the MSL nor for any system. The relative optimality of organ function resulting from an adaptation predicts that the MSL’s immunological filter preferentially eliminates microbes while limiting sperm clearance. Specifically, we ask: (1) Do MSL cells distinguish between harmful (microbes) from harmless (sperm) non-self - i.e. do they selectively phagocytise microbes while sparing sperm? (2) Does seminal fluid modulate female immunity? (3) Does immune response against bacteria influence sperm passage? We coupled an *in vivo*/*in vitro* approach of controlled manipulation of female reproductive immune cells with a high-throughput flow cytometry platform to quantify phagocytosis under different reproductive and microbial challenges. Our results demonstrate that discriminatory phagocytosis in innate reproductive immunity exists and that both sexes contribute to it.

## Methods

### Animal husbandry

*Cimex lectularius* laboratory population F4 from the laboratory stock at TU Dresden was originally collected from a bedbug infestation in 2006 in London, UK and has since then been maintained in different laboratories. We kept them at 27° C, 70 % rel. humidity, 12 h light : 12 h dark cycle in cylindrical 60 ml polystyrene containers (Kartell S.p.A., Noviglio, Italy) with a 200 µm mesh glued to the lid. Each vial contained a sheet of folded filter paper to serve as an oviposition substrate. We housed 25 males and 25 females per container, allowed them to mate and lay eggs for one week. Afterwards, the adults were transferred to a fresh vial. All animals were fed on human blood weekly following an established protocol (Reinhardt *et al*., 2003). We collected 5^th^ instar larvae after feeding and placed them individually in separate wells of a 96-well plate covered with a perforated silicone lid. We kept them in the plates for a week to allow them to develop into adulthood. After this time, we sorted these virgin adults into female and male virgin groups of 20 to 40 individuals per container. Before experiments, we fed the virgins once a week for three times, using them 5 to 16 days after the last blood meal (19 to 30 days post sex separation) to minimise developmental, age, and physiological variations among individuals.

### Isolation of mesospermalege cells, seminal fluid, and sperm

Each animal was surface cleaned with a cotton swab soaked in 70 % (v/v) ethanol and euthanised by head/thorax-compression before dissection.

#### Female mesospermalege cell preparation

We define the cells contained in the MSL as haemocyte-like cells rather than haemocytes (as they were called in older literature) since a) they do not circulate or reside in the open haemocoel and b) we yet have no evidence for an ontology shared with circulating haemocytes. We prepared the mesospermalege cells by tearing the abdomen with two forceps, submerging the posterior portion containing the spermalege in low retention fluid (LRF) composed of 50 % (v/v) Leibovitz L15 medium without L-Glutamin (Biowest SAS, Nuaille, France), 30 % (v/v) anticoagulant saline developed for triatomine bugs (NaCl 62 mM, EDTA disodium salt 10 mM, citric acid 26 mM, trisodium citrate dihydrate 30 mM, glucose 100 mM, pH 6.5; modified after de Azambuja *et al*., 1991) and 20 % (v/v) heat inactivated foetal bovine serum (FBS, Gibco TM, Thermo Fisher Scientific, Waltham, USA) at pH 6.9. We carefully and completely removed the MSL from the attached epidermis, removed the surrounding fat body and rinsed the MSL successively in ≥ 5 50µl drops of LRF to remove tissue debris. Next, we opened the organ with fine forceps in 50 µl LRF and released the inner cell mass into the medium by repeated gentle pipetting, discarded the enveloping cell layer, and filtered the cell suspension through a 40 µm cell strainer (Greiner BioOne International GmbH, Kremsmünster, Austria). The MSL cell suspensions contained approximately 500 cells/µl (range: 340–700 cells/µl; data not shown) in LRF.

#### Male genital tract preparation

The reproductive system of virgin males was extracted by pulling the abdomen with fine forceps and rinsed by transferring through at least five 50 µl drops of sterile phosphate-buffered saline, pH 7.4 (PBS; Carl Roth GmbH & Co KG, Karlsruhe, Germany).

#### Seminal fluid extraction

The left and right seminal fluid containers were pinched at their base and removed from the vas deferens. The tissue surface was blotted dry with low-lint tissue paper; the seminal fluid containers were transferred to a microcentrifuge tube and opened with an A3 insect pin (Watkins & Doncaster, Leominster, UK). After centrifugation (14,000 × g, 4° C, 5 min), seminal fluid from 10–50 males was pooled and either used fresh or stored at -80°C.

#### Sperm extraction

We isolated sperm by squeezing the left and right vasa deferentia with forceps in a drop of PBS.

### Phagocytosis targets

Phagocytosis is characterised by engulfment of particles followed by fusion of the resulting phagosome with an acidic lysosome, forming a phagolysosome where degradation of ingested particles occurs in the acidic environment (pH 4.5 – 5.0; Flannagan *et al*., 2012; Stuart and Ezekowitz, 2005). Particles conjugated to pH-sensitive fluorochromes allow tracking phagocytosis since the fluorescence signal intensity increases at acidic pH (Lindner *et al*., 2020). We used this method to determine phagocytosis in *C. lectularius* MSL cells. *In vivo* quantification is challenging due to limited, localised contact between MSL cells and targets. To address this, we established an *in vitro* phagocytosis assay using pH-sensitive pHrodo^TM^ or Protonex^TM^ Green 500-conjugated particles. For this study, we define phagocytosis as the proportion of MSL cells that contain the non-self particle of interest: sperm, bacteria, inert latex beads. Henceforth, we only speak of phagocytosis, but we are aware there are more aspects to phagocytosis than this quantitative measure.

#### Latex beads

Commercially available 0.72 µm diameter latex beads conjugated to the pH-sensitive fluorochrome Protonex^tm^ Green 500 (AAT Bioquest, Inc., Pleasanton, USA) were used to assay phagocytosis of abiotic particles.

#### Bacteria

Commercially available dead *Escherichia coli* (Gram-negative) and *Staphylococcus aureus* (Gram-positive) conjugated to pH-sensitive fluorochromes, either pHrodo^TM^ Green or pHrodo^TM^ Red (pHrodo^TM^ Green *E. coli* BioParticles^TM^, pHrodo^TM^ Green *S. aureus* BioParticles^TM^, pHrodo^TM^ Red *E. coli* BioParticles^TM^, pHrodo^TM^ Red *S. aureus* BioParticles^TM^; all Thermo Fisher Scientific, Waltham, USA), were used to assay phagocytosis of bacterial targets.

#### Sperm

We developed a method for pHrodo^TM^ staining of unfixed, freshly isolated bed bug sperm. Sperm from n = 4 individuals (≈ 4 × 10⁶ total sperm) were pelleted by centrifugation (200 × g, 4 °C, 5 min) through a 40 µm cell strainer (EasyStrainer™ Small; Greiner Bio-One, Kremsmünster, Austria). 10 µg pHrodo™ iFL STP ester Green or 10 µg pHrodo™ iFL STP ester Red (both Thermo Fisher Scientific, Waltham, USA) were dissolved in 5 µl DMSO and diluted in 1 ml isotonic sodium carbonate buffer (95.0 mM NaHCO_3_, 1.5 mM Na_2_CO_3_, 59.3 mM NaCl). The pellet was resuspended in this labelling solution and incubated in the dark at room temperature for 2 h on a RM-810 roller mixer (Sysmex K.K., Kobe, Japan). Unbound dye was removed by washing: 1 ml LRF was added, followed by centrifugation (2470 × *g*, 5 min). This step was repeated at least three times until the supernatant was colourless. The final pellet was resuspended in 40 µl LRF. Sperm concentration was determined using a Neubauer improved counting chamber (Glaswarenfabrik Karl Hecht GmbH & Co. KG, Sondheim vor der Rhön, Germany). Labelled sperm were stored in LRF at 4 °C and used the following day.

### Phagocytosis quantification by fluorescence microscopy

#### Phagocytosis assay

Single MSL cell suspension in LRF were seeded in Flexiperm^TM^ 12-well microvolume culture chamber wells (Sarstedt AG & Co. KG, Nümbrecht, Germany) attached to glass coverslips. Phagocytosis targets (pHrodo^TM^ conjugated bacteria or Protonex^TM^ Green 500 conjugated latex beads, see above) were added to a final concentration of 8.7 ×10^4^ particles per µl. Negative controls contained only MSL cells. Then, we incubated the culture for 210 minutes at 26°C in a dark moist chamber, added 100 µg per µl Hoechst 33342 (Sigma-Aldrich, Waltham, USA) stock solution to a final concentration 4.5 µg per µl, incubated for another 30 minutes at 26 °C in the dark, and imaged immediately.

We defined the incubation times by preliminary phagocytosis assay time series (Supplementary Data: *Optimisation of in vitro phagocytosis assays using pHrodo^TM^ and Protonex^TM^ pH-sensitive fluorochromes*; Supplementary Figs. SD 3-5). Optimum phagocytosis time for pHrodo^TM^ and Protonex^TM^ signal intensity and cell viability was 4 h. Longer incubation times decreased the percentage of viable cells without markable pHrodo^TM^ intensity increase.

#### Cell imaging

We used combined fluorescence and bright-field microscopy using a Leica DMi8 microscope equipped with filter cubes for Y3 (for pHrodo^TM^ Red signal detection), GFP (for pHrodo^TM^ Green and Protonex^TM^ Green 500 signal detection) and DAPI (for Hoechst 33342 detection), and a DFC450C colour camera (all Leica Microsystems GmbH, Wetzlar, Germany) for live imaging of MSL cells and detection of phagocytosis. For qualitative analysis, confocal laser scanning microscopy was performed using a Zeiss LSM 880 AxioObserver confocal laser scanning microscope, using 355 nm, 440 nm and 594 nm lasers and 63x objective (Carl Zeiss Microscopy GmbH, Jena, Germany).

#### Phagocytosis quantification

We randomly selected photomicrograph frames and analysed them with Fiji ImageJ 1.54, plugin “Counter” (Schindelin *et al*., 2012). At least 100 cells were analysed per sample, with an aimed minimum of 200. We analysed all cells in each microphotograph frame; therefore, sample sizes vary between treatments and animals. For exact sample sizes, see Supplementary Tables S1 and S2.

### Phagocytosis quantification by flow cytometry

#### Phagocytosis assay

Single MSL cell suspension in LRF and phagocytosis targets (pHrodo^TM^-conjugated bacteria at a ratio of approx. 200 bacteria per MSL cell, i.e. 8.33 × 10^5^ bacteria per µl, and/or approx. 1 pHrodo^TM^-conjugated spermatozoon per MSL cell, i.e. 417 sperm per µl) were mixed in low-bind protein 1.5 ml reaction vials (Sarstedt AG & Co. KG, Nümbrecht, Germany) on a roller mixer for 3 h at room temperature in the dark. When two phagocytosis targets were offered simultaneously, one target was pHrodo^TM^ Red labelled and the other pHrodo^TM^ Green to distinguish between the targets. Calcein Blue AM Viability Dye (Thermo Fisher Scientific, Waltham, USA) was added to a final concentration of 10 µM, incubated on the roller mixer for 20 minutes, centrifuged at 200 × g at room temperature for 5 minutes, and the supernatant was discarded. The cell pellet was resuspended in 50 µl LRF containing 10 µM DRAQ5^TM^ DNA dye (Miltenyi Biotec B.V. & Co. KG, Bergisch Gladbach, Germany) and incubated for 20 minutes on the roller mixer. Finally, 7-AAD stock solution (7-Aminoactinomycin D; dead cell marker; Becton, Dickinson and Company, Franklin Lakes, USA) was added at a 1:10 (v/v) ratio 10 minutes before analysis.

#### Flow cytometry panel design

We analysed the cells using a BD FACSymphony^TM^ S6 Cell Sorter (Becton, Dickinson and Company, Franklin Lakes, USA) at the Formed Flow Cytometry Core Unit of the Justus Liebig University Gießen, Gießen, Germany. Flow cytometry data were gated and analysed, and flow cytometry plots were generated using FlowJo v10 (Becton, Dickinson and Company, Franklin Lakes, USA). The fluorescence intensity compensation matrix for the five-colour detection panel (Calcein Blue, pHrodo^TM^ Green, pHrodo^TM^ Red, 7-AAD, DRAQ5^TM^; see Supplementary Table 5) was developed using growing *Drosophila melanogaster* Schneider-2 cell line S2-DGRC (RRID:CVCL_TZ72; Schneider, 1971) in fresh Schneider’s cell culture medium containing 5 % (v/v) FBS and the phagocytosis targets and vital dyes as outlined above.

#### Phagocytosis assay and quantification

Only live (7-AAD negative, Calcein Blue positive) nucleated (DRAQ5^TM^ positive) MSL cells were included in quantitative phagocytosis analysis. Debris and cell doublets were excluded by gating (FSC vs. SSC plot and FSC vs. FSC-Area plot, respectively; Supplementary Fig. SD 6). We tested the SSC/FSC of fat body cell suspensions in separate runs and found that fat body cells show a distinct FSC/SSC profile that did not occur in MSL suspensions used in our experiments (data not shown). Each sample was analysed completely, but the number of cells analysed varied between samples (see Supplementary Table 3). Cells were assigned to “no phagocytosis” (negative for pHrodo^TM^ Red and pHrodo^TM^ Green; Q4 in flow cytometry plots); “pHrodo^TM^ Red-positive” (Q1 + Q2 in flow cytometry plots); “pHrodo^TM^ Green-positive” (Q3 + Q2 in flow cytometry plots); and “double positive” (Q2 in flow cytometry plots).

### Experimental design phagocytosis of bacteria and inert beads after mating and simulated mating-related wounding

*To determine the influence of mating and mimicked mating wounds of the mesospermalege on phagocytosis,* and *in vivo sperm quantification*, females were subjected to one of the following treatments: (1) an autoclaved 0.14 mm diameter stainless steel A3 insect pin (Watkins & Doncaster, Leominster, UK) attached to a 100 µl disposable pipette tip was inserted in a posterior-to-anterior direction at a 45° angle, approx. 0.5 mm deep into the inner angle of the ectospermalege at the segment boundary between abdominal sternites 5 and 6 of virgin females, mimicking a naturally occurring mating wound (wounding control); (2) virgin females were mated with virgin males for 60 seconds (mated); or (3) virgin, untreated females (naive virgin). MSL cell suspensions from treatments (1) and (2) were collected at 2 h and 16 h post-procedure, resulting in five groups: untreated virgins, 2 h/16 h post-wounding, and 2 h/16 h post-mating (N = 8 per group, total N = 40). Phagocytosis was quantified according to *Phagocytosis quantification by fluorescence microscopy. Statistical analyses*. All statistical analyses were performed in R v4.5.2 (R Core Team, 2025) using RStudio v2026.08.1-195 and the packages DHARMa (Hartig, 2026), glmmTMB (Brooks et al., 2017), car (Fox and Weisberg, 2019), and emmeans (Lenth and Piaskowski, 2026). For linear models, assumptions were assessed using residual-versus-fitted-value plots, normal Q–Q plots, and Shapiro–Wilk tests. For generalised linear mixed models, model fit was assessed using simulation-based residual diagnostics implemented in DHARMa.

We analysed treatment effects (mating, wounding control, naive virgin) using one-way ANOVA with the lm() function. When the overall treatment effect was significant, we assessed pairwise differences among groups using estimated marginal means with Tukey adjustment for multiple comparisons. The overall treatment effects were not significant for *E. coli* and *S. aureus*, so we performed no *post hoc* pairwise comparisons. For latex beads, the overall treatment effect was significant, and we performed Tukey-adjusted pairwise comparisons.

To test whether the most extreme bacterial assay means were associated with assay time, we ranked the six treatment means from lowest to highest and classified the six lowest and six highest means as “low” and “high,” respectively. We then constructed a 2 × 2 contingency table crossing extreme-mean category (lowest versus highest) with assay time (2 h versus 16 h). The association was evaluated using a two-sided Fisher’s exact test. Because one cell of the contingency table contained no observations, the odds ratio was unbounded; we therefore report the exact odds ratio and its exact 95 % confidence interval.

#### Quantification of in vivo sperm phagocytosis

We scored female samples for the presence or absence of Hoechst 33342 labelled sperm nuclei within MSL cells at 2 h and 16 h after mating. For each female sample, the outcome was recorded as positive if at least one MSL cell contained an ingested sperm head and negative otherwise. We compared the frequency of positive samples between time points using a two-sided Fisher’s exact test on a 2 × 2 contingency table. The odds ratio was calculated with the 2 h group as the reference category, and exact 95 % confidence intervals were reported. Because no samples were negative at 16 h, the estimated odds ratio was zero, and its confidence interval was bounded at zero.

### Experimental design bacteria- and latex bead-phagocytosis modulation by seminal fluid

*To determine the influence of seminal fluid on phagocytosis*, 5 µl of MSL cell suspensions from virgin females in LRF were transferred into each of six wells of a microvolume culture chamber. We added freshly collected seminal fluid pooled from 8 to 15 virgin males to three wells (final concentration, 4.3 % v/v) and added an equal volume of LRF to three additional wells to normalise cell and particle concentrations. As controls, we included one well containing MSL cells alone and one well containing MSL cells plus seminal fluid to rule out false-positive phagocytosis events. Phagocytosis was quantified according to *Phagocytosis quantification by fluorescence microscopy*.

#### Statistics

We fitted beta-distributed generalised linear mixed models (GLMM) with a logit link using glmmTMB. We modelled phagocytosis target, seminal fluid treatment, and their interaction as fixed effects, and replicate as a random intercept. *Post hoc* contrasts using emmeans were performed to compare seminal fluid (SF) treatment with medium control (LRF) separately for each phagocytosis target. We adjusted *p*-values according to Benjamini-Hochberg (BH).

### Experimental design high throughput quantification of seminal fluid effect on competitive sperm and bacteria phagocytosis

*To measure the phagocytosis-modulating effect of seminal fluid*, we split the MSL cell suspension from each individual into equal volumes, adding seminal fluid to 4.3 % (v/v) final concentration immediately before adding phagocytosis targets to one half, while the other half received an equal volume of LRF. Phagocytosis targets were added in the following combinations to each aliquot: sperm pHrodo^TM^ Green alone; sperm pHrodo^TM^ Green and *E. coli* pHrodo^TM^ Red simultaneously; sperm pHrodo^TM^ Green and *S. aureus* pHrodo^TM^ Red simultaneously; and *E. coli* pHrodo^TM^ Green and *S. aureus* pHrodo^TM^ Red simultaneously. Each experiment was performed with *n* = 8 biological replicates.

#### Statistics. MSL-cell phagocytosis of sperm without bacteria present

The effect of seminal fluid on the proportion of MSL cells that phagocytised sperm was analysed using a beta-distributed GLMM with a logit link using glmmTMB, with seminal fluid treatment as a fixed effect and replicate as a random intercept. The treatment effect was evaluated with a Type II Wald χ^2^-test using the Anova function from the car package (Fox and Weisberg, 2019).

#### MSL-cell phagocytosis of sperm with bacteria present

The effect of seminal fluid on the phagocytosis of simultaneously presented sperm and *E. coli* was assessed using a beta-distributed GLMM with a logit link using glmmTMB, with seminal fluid treatment, phagocytosis target, and their interaction as fixed effects and replicate as a random intercept. A phagocytosis target-specific dispersion model was included (dispformula = ∼ target). The corresponding analysis for simultaneously presented sperm and *S. aureus* used the same model structure. Because the beta distribution does not accommodate zero values, a constant of 0.000001 was added to the response values in this analysis before model fitting.

#### Simultaneous MSL-cell phagocytosis of E. coli and S. aureus

The proportion of MSL cells that phagocytised *E. coli* and *S. aureus* when presented simultaneously in the presence of seminal fluid was analysed using a beta-distributed GLMM with seminal fluid treatment, phagocytosis target, and their interaction as fixed effects and replicate as a random intercept. A phagocytosis target-specific dispersion model was included (dispformula = ∼ target).

### Measurement of sperm migration success by seminal conceptacle volumetry

To examine the potential influence of bacterial challenge on sperm migration, we measured the volumes of the sperm storage organs of female bed bugs.

#### Treatments

Naive virgin female *C. lectularius* were assigned to one of the following treatments: (1) non-immune stimulated (naive), virgin (*n* = 11 animals analysed); (2) non-immune stimulated (naive), mated (*n* = 16 animals analysed); (3) sterile pricked (wounded), mated (*n* = 14 animals analysed); (4) dead *E. coli* K12 D31 pricked, mated (*n* = 16 animals analysed).

#### Immune challenge (3, 4)

The females were surface cleaned with a cotton swab soaked in 70 % (v/v) ethanol. An autoclaved 0.14 mm diameter stainless steel A3 insect pin (Watkins & Doncaster, Leominster, UK) attached to a 100 µl disposable pipette tip was dipped either into 0.9 % NaCl solution (B. Braun Melsungen AG, Melsungen, Germany) or an autoclaved *E. coli* K12 D31 (Monner *et al*., 1971) pellet. The female was held in position under a Stemi 305 dissecting microscope (Carl Zeiss Microscopy GmbH, Jena, Germany) using forceps. Then, the needle was inserted about 0.5 mm deep with the tip pointing anteriorly at the apex of the ectospermalege at a 45° angle relative to the ventral surface of the female’s abdomen, held in place for 2 seconds, and gently removed.

#### *Mating* (2, 3, 4)

We placed one virgin female and one virgin male bed bug in a 55 mm diameter plastic Petri dish (VWR International, Radnor, USA) lined with filter paper (Th. Geyer GmbH & Co. KG, Renningen, Germany). After the onset of mounting, the animals were allowed to mate for 60 seconds and then separated using forceps. Immune-challenged animals (3, 4) were mated within 10 minutes after immune stimulation. After mating, we kept the animals individually in 96-well flat-bottom polystyrene cell culture plates for 24 h.

#### Volumetric measurement

We dissected the seminal conceptacles and placed them in an improved Neubauer counting chamber with a 100 µm chamber depth (Glaswarenfabrik Karl Hecht GmbH & Co. KG, Sondheim vor der Rhön, Germany). The chamber was covered with a counting-chamber coverslip, which we weighted with an M12 hexagonal nut (4.6 g) to ensure uniform contact and chamber depth across samples. Then we photographed the seminal conceptacles with a Stemi 305 dissecting microscope equipped with a mounted Axiocam 212 colour microscopy camera (Carl Zeiss Microscopy GmbH, Jena, Germany). The outline of each seminal conceptacle was measured using FIJI ImageJ 1.54 with the plugin “Measure” (Schindelin *et al.,* 2012). The volume [nl] of each organ was calculated with this formula: measured area [µm^2^] × chamber depth (100 µm) × 1 × 10^-6^.

#### Statistics

We analysed seminal conceptacle volume [nl] using one-way ANOVA with the lm() function, with the combined factor of seminal conceptacle position, mating status and immune challenge as a fixed effect. Pairwise differences among groups were assessed using estimated marginal means with Tukey adjustment for multiple comparisons.

#### Graphics

A hand-drawn situs of a female *C. lectularius* was digitised using a graphic tablet (Wacom Cintiq 16, Wacom K.K., Kazo, Japan) and Clip Studio Paint Pro Software V 1.10.13 (Celsys Inc., Tokyo, Japan). All Figures were assembled and annotated using Inkscape v1.4.2 (https://inkscape.org/).

## Results

MSL cells phagocytised both biotic and abiotic targets *in vitro*, including inert latex beads, Gram-negative *E. coli*, Gram-positive *S. aureus*, and sperm (Fig. 1). Most MSL cells phagocytised bacteria or latex beads (mean ± SD percentage) when analysed by microscopy (Figs. 1-3; Supplementary Tables S1, S2): *E. coli,* 72.46 ± 15.70; *S. aureus*, 60.62 ± 18.14; latex beads, 54.27 ± 13.80 (Fig. 2, Supplementary Table S2); and 31.39 ± 11.72 % phagocytised sperm (analysed by flow cytometry: Fig. 4; Supplementary Table S3).

**Figure 1.**
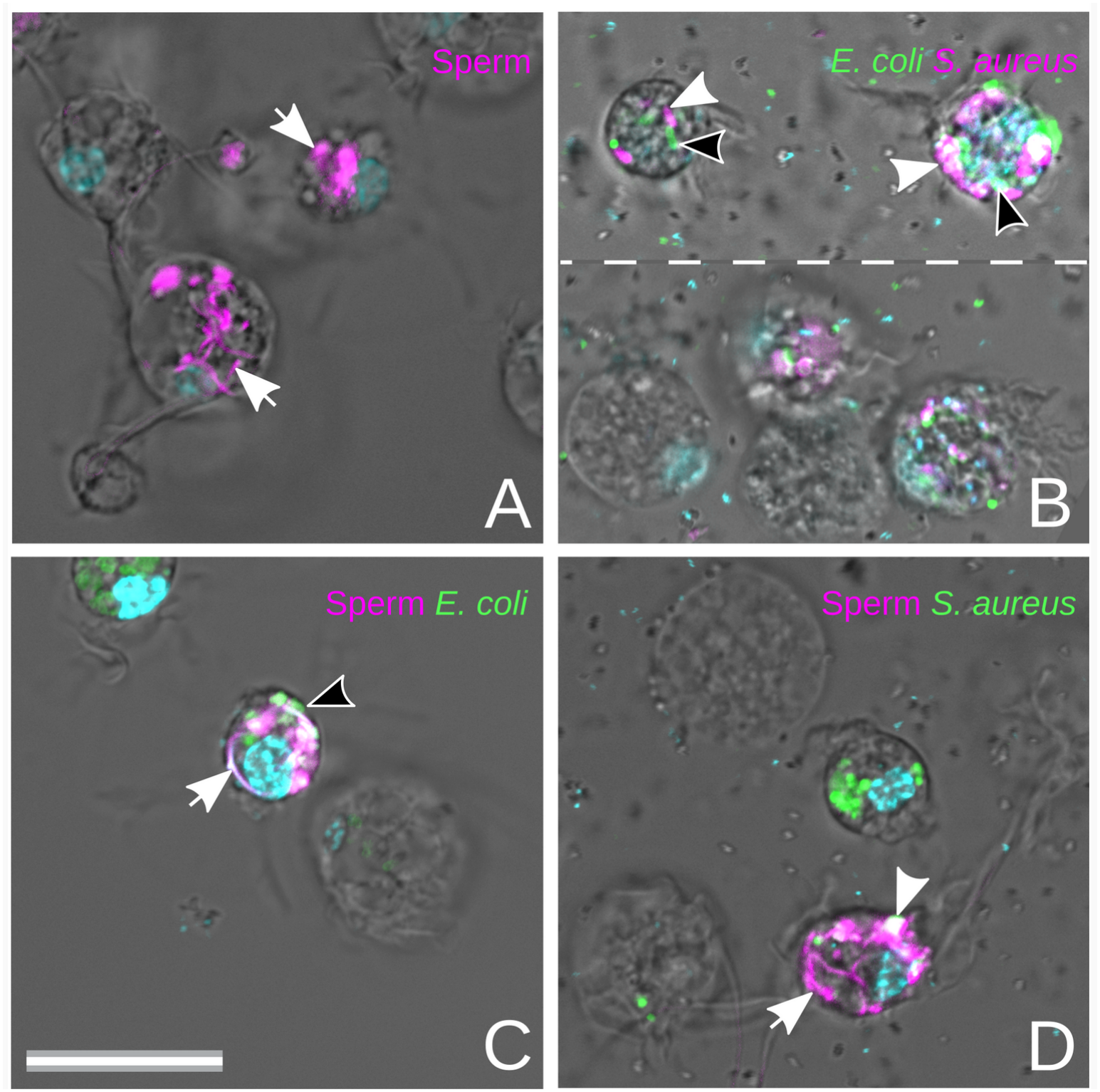
Mesospermalege (MSL) cells phagocytise foreign particles *in vitro*. Phagocytosis targets labelled with pHrodo^TM^ were co-incubated with MSL cells from virgin female bed bugs for 240 minutes and then imaged using confocal laser scanning microscopy (CLSM). Successful phagocytosis is indicated by a strong fluorescence signal (magenta or green). Nuclei stained with Hoechst 33342 are in cyan. A high fluorescence signal intensity of the pHrodo^TM^ labelled particles (pHrodo^TM^ Red in magenta; pHrodo^TM^ Green in green) inside the MSL cells indicates true phagocytosis and digestion of the particles in acidic phagolysosomes (see also Supplementary Figures SD 3 – 5). A) Sperm isolated from virgin male bed bugs are phagocytised by MSL cells (white arrows). B) Cells phagocytising *S. aureus* (magenta, white arrowhead) may also ingest *E. coli* (green, black arrowhead) or vice versa. C) MSL cells phagocytising sperm (magenta, white arrow) often also contain *E. coli* (green, black arrowhead) when both targets are offered simultaneously. D) Cells containing sperm (magenta, black arrowhead) do often also contain *S. aureus* (green, white arrow) when offered simultaneously. Scale bar in C equals 20 µm is valid for all pictures.

**Figure 2.**
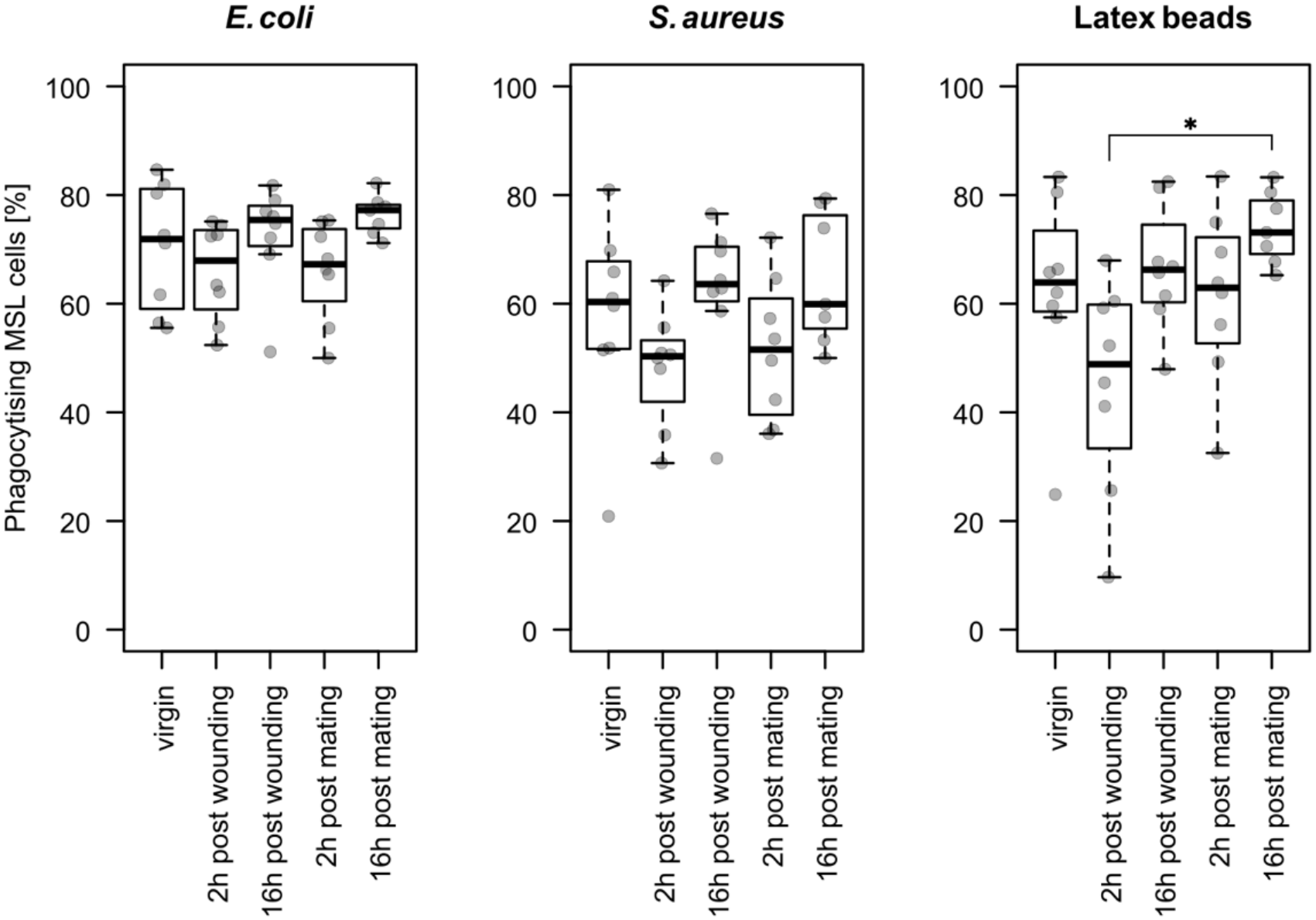
Wounding and mating temporarily lower phagocytic activity of the MSL. The proportion of phagocytising MSL cells was measured via fluorescence microscopy. A) For *E. coli* and B) *S. aureus*, the proportion of phagocytising MSL cells was lower 2 hours after wounding and mating than in virgin controls, while the treatment effects were not significant (Linear regression model: *E. coli*: *F*(4, 34) = 1.81, *p* = 0.1496; *S. aureus*: *F*(4, 34) = 1.96, *p* = 0.1226). C) For latex beads, the proportion of phagocytising MSL cells differed significantly between the treatments (Linear regression model: *F*(4, 34) = 3.73, *p* = 0.0128). Females assayed 2 h after wounding showed a significantly lower proportion of phagocytising MSL cells than females assayed 16 h after mating (Tukey-adjusted pairwise comparison: estimate = -28.77, SE = 7.85, t_34_ = 3.666, adjusted *p* = 0.0070), indicated by an asterisk (*). Boxplots show medians, IQRs, whiskers to data within 1.5 × IQR, and individual observations (grey circles).

**Figure 3.**
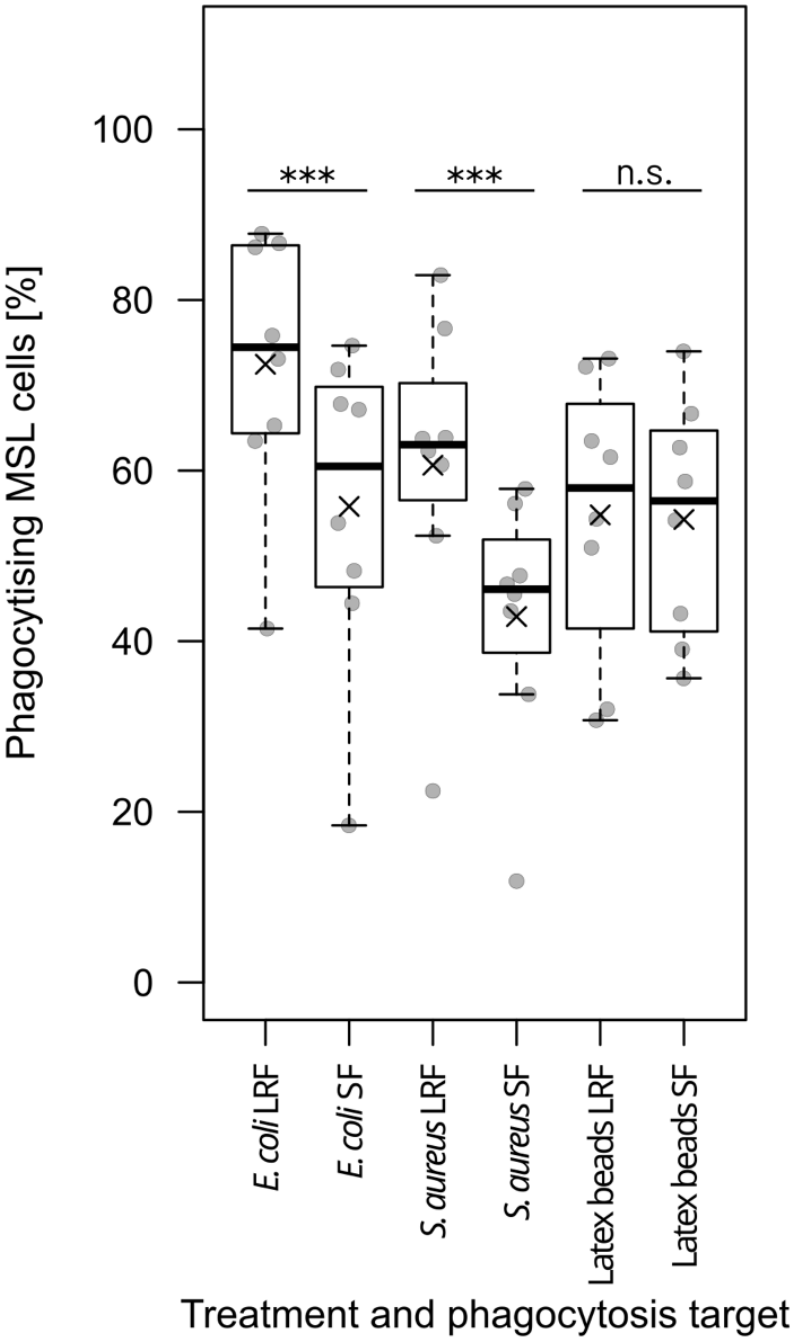
Seminal fluid modulates mesospermalege-cell phagocytosis of *E. coli* and *S. aureus*. The proportion of phagocytising MSL cells was quantified by fluorescence microscopy using a split-sample assay. Each mesospermalege was divided into six parts and distributed among three SF and three LRF wells, with each well containing one target: *E. coli*, *S. aureus*, or inert latex beads. Seminal fluid (SF) significantly reduced the proportion of phagocytising MSL cells compared to the control with medium only (LRF) for *E. coli* (BH-adjusted pairwise comparisons: estimate = -0.795, SE = 0.217, *z* = -3.664, adjusted *p* = 0.0002) and *S. aureus* (estimate = -0.755, SE = 0.207, *z* = -0.645, adjusted *p* = 0.0003), but not for latex beads (estimate = 0.0298, SE = 0.210, *z* = 0.142, adjusted *p* = 0.887). For a complete list of pairwise comparisons, please see supplementary information (Fig. SD 1 and Table S2). Boxplots show medians, IQRs, whiskers to data within 1.5 × IQR, individual observations (grey circles), and group means (crosses). Asterisks indicate significant differences between treatment (SF) and control (LRF) for each target (***, *p* ≤ 0.001).

**Figure 4.**
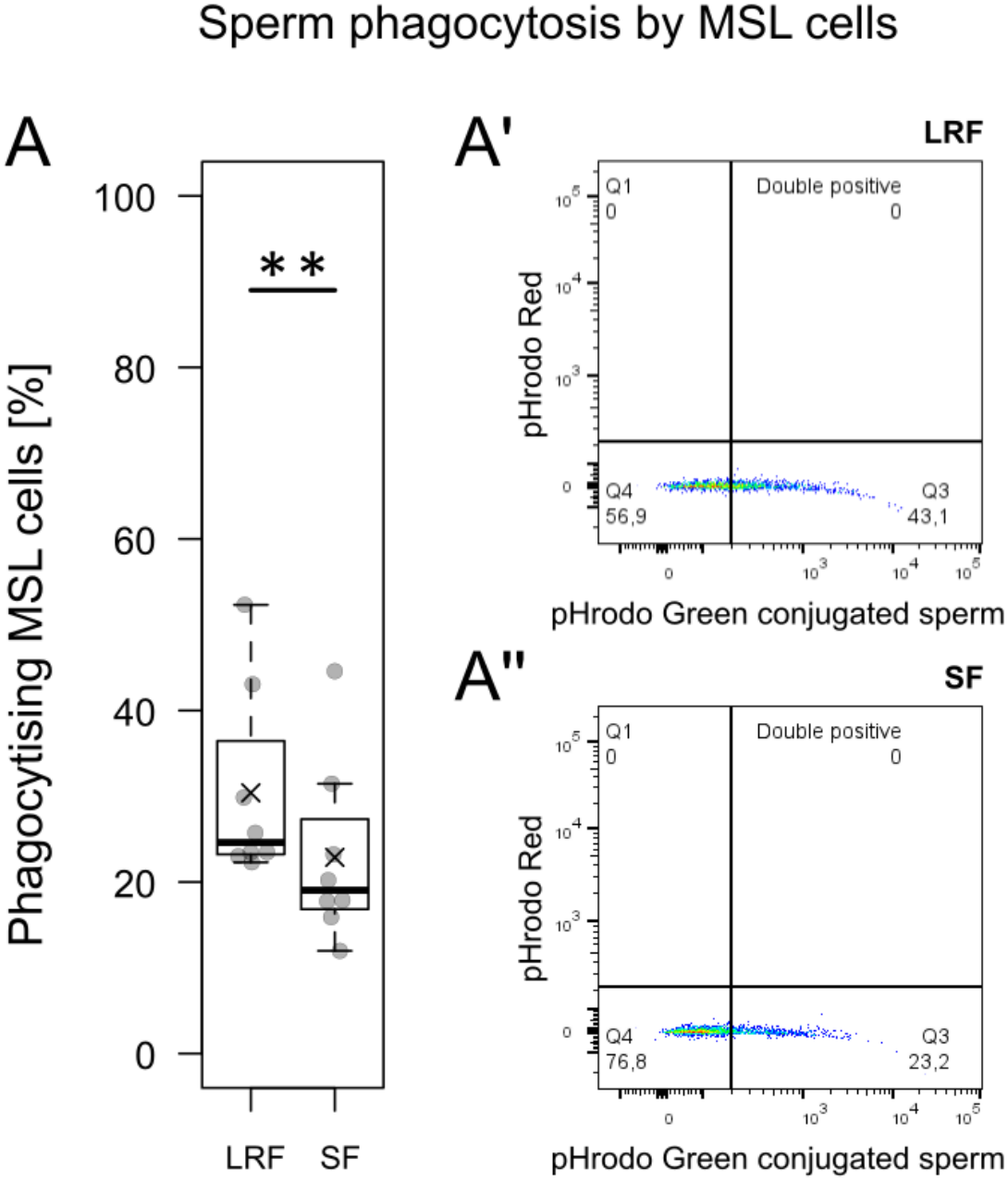
Seminal fluid modulates phagocytosis of sperm by mesospermalege cells. The proportion of phagocytosing MSL cells was quantified by flow cytometry. *n* = 8 paired samples were analysed. A) Seminal fluid (SF) decreased the proportion of MSL cells with ingested sperm significantly compared to the control in LRF (beta-distributed GLMM with logit link: *χ*² = 9.11, *df* = 1, *p* = 0.0025 (**); data available in Supplementary Table S3). Boxplots show medians, IQRs, whiskers to data within 1.5×IQR, and individual observations (grey circles). A’ & A’’) Representative fluorescence-fluorescence density dot plots depicting the proportion of sperm phagocytosing cells (Q3) in A’) the control medium (LRF) and A’’) seminal fluid. The colour gradient indicates density from lowest to highest (blue, green, yellow, red). Abbreviations: LRF, medium control; SF, 4.3 % (v/v) seminal fluid.

Individual MSL cells phagocytised simultaneously offered targets of different origin (Fig. 1B–D). These findings were reproducible between fluorescence microscopy and flow cytometry (Figs. 1,5; Supplementary Table S3).

**Figure 5.**
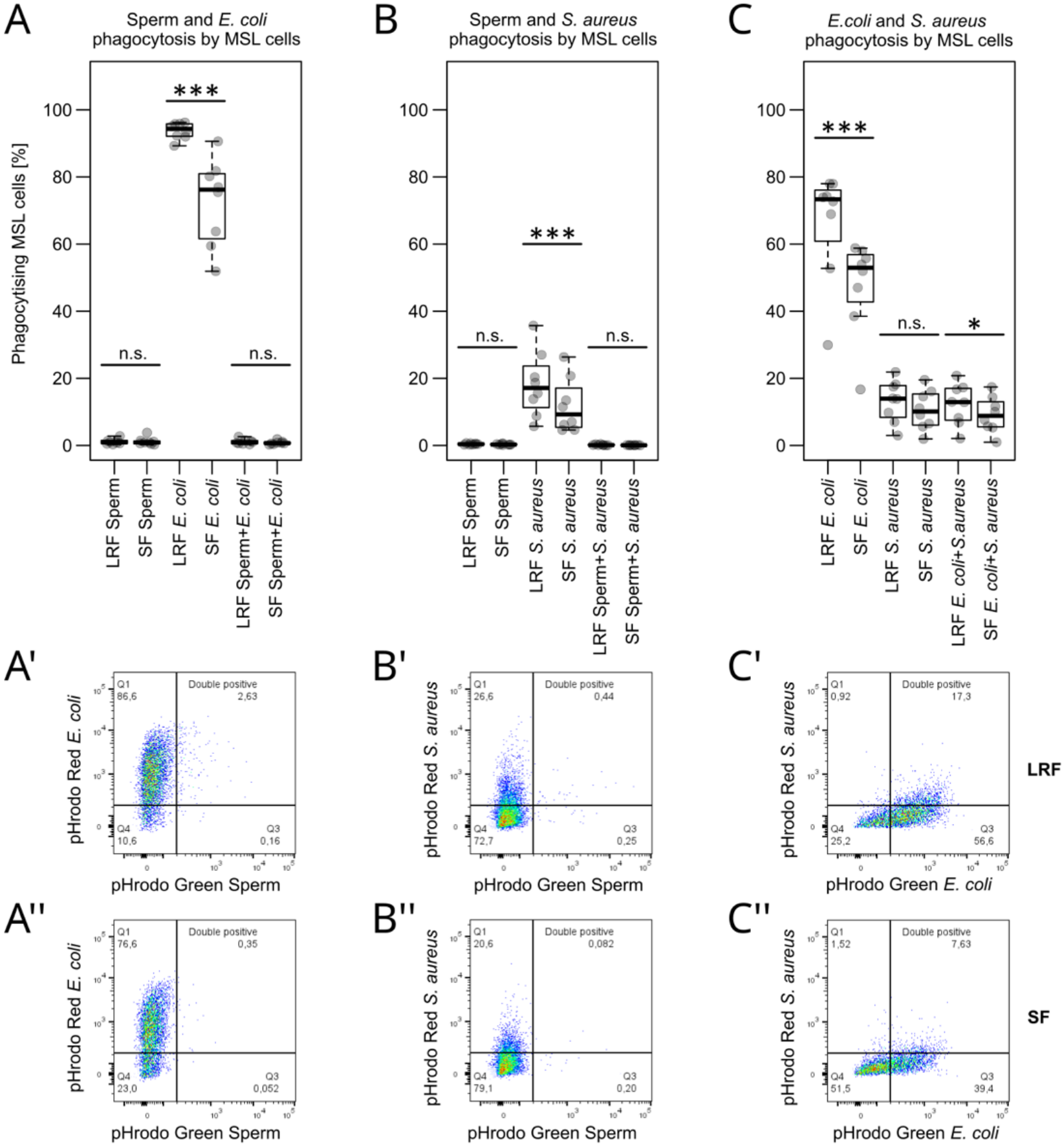
Seminal fluid alters bacterial uptake during co-exposure to sperm and bacteria. The proportion of phagocytosing MSL cells was quantified by flow cytometry. Seminal fluid (SF; 4.3 % v/v) was compared with the medium control (LRF). Phagocytosis targets (bacteria + sperm or different bacteria species) and seminal fluid were offered simultaneously. A) Sperm + *E. coli*: SF significantly reduced the proportion of *E. coli*-containing cells compared with LRF but did not affect sperm ingestion or the proportion of sperm/*E. coli* double-positive cells. B) Sperm + *S. aureus*: SF significantly reduced the proportion of *S. aureus*-containing cells but did not affect sperm ingestion or sperm/*S. aureus* double-positive cells. C) *E. coli* + *S. aureus*: SF significantly reduced the proportions of *E. coli*-containing cells and *E. coli*/*S. aureus* double-positive cells, but not *S. aureus*-containing cells. A’-A’’, B’-B’’, C’-C’’: Representative fluorescence-density dot plots for LRF and SF. In A) and B), bacteria-containing cells are represented by Q1 + Q2 and sperm-containing cells by Q2 + Q3. In C), *E. coli*-containing cells are represented by Q2 + Q3 and *S. aureus*-containing cells by Q1 + Q2. Q2 represents double-positive cells. Test statistics are provided in the main text. Asterisks indicate significant differences between SF and LRF (*, p ≤ 0.05; **, p ≤ 0.01; ***, p ≤ 0.001). Boxplots show medians, IQRs, 1.5xIQR whiskers, and individual observations (grey circles). In density plots, Q1-Q4 represent red-only, double-positive, green-only, and non-phagocytic cells, respectively; the colour gradient indicates event density from low (blue) to highest (red).

Phagocytosis was detected regardless of whether the cells were derived from virgin, locally wounded, or mated females (Fig. 2). For *E. coli* or *S. aureus*, phagocytosis did not differ between treatments (Linear regression model: *E. coli*: *F*(4, 34) = 1.81, *p* = 0.1496; *S. aureus*: *F*(4, 34) = 1.96, *p* = 0.1226; Fig. 2, left and middle panel) but for latex beads, it did (Linear regression model: *F*(4, 34) = 3.73, *p* = 0.0128; Fig. 2, right panel). The treatment pattern was similar across the three target types (bacteria, beads) (Fig. 2): Females showed the highest phagocytosis 16 h after mating, and the lowest 2 h after mating or wounding. Marginally non-significant higher phagocytosis was observed at 16 h than at 2 h after wounding (Tukey-adjusted pairwise comparison: estimate = 21.35, SE= 7.58, t_34_=2.817, p = 0.0577). At 16 h, phagocytosis was comparable to that of virgin females following both mating (estimate = +11.48) and wounding (estimate = −4.07).

Two hours after mating or wounding, phagocytosis always showed the lowest average, 16 h after mating or wounding the highest. The variation was sizeable; focussing on the two bacterial targets only, we observed that the four lowest treatment means occurred at 2 h after mating or wounding, whereas all four highest means occurred after recovery at 16 h. This pattern is unlikely to have arisen by chance (for the two bacteria species: Fisher‘s exact test: two-sided *p* = 0.0286, OR = ∞, 95 % CI [1.339, ∞]). Specifically, in the wound treatments, it was reduced by 4.5 (*E. coli*) to 17.3 percentage points (latex beads), in mated treatments by 1.0 (latex beads) to 6.1 percentage points (*S. aureus*). After 16 h, phagocytosis had always returned to levels observed in virgin females (Fig. 2).

Two hours after mating, four of eight females (50 %) had phagocytised sperm, 16 h after mating, 7 of 7 females did (Fisher’s exact test: two-sided *p* = 0.077, OR = 0.00, 95 % CI [0.00,1.43]). Phagocytosis increased from 2 h after mating to 16 h after mating from a median of 0.25 % (IQR 0.0 – 0.68) to 2.93 % (IQR 2.79 – 4.75) (Supplementary Table S1).

### Seminal fluid modulates phagocytosis

Phagocytosis differed significantly between targets (Beta-distributed GLMM with logit link: *χ²* = 15.35, *df* = 2, *p* < 0.001) (Fig. 3). The effect of seminal fluid on phagocytosis also differed with target (Beta-distributed GLMM with logit link: interaction SF treatment x phagocytosis target: *χ²* = 8.36, *df* = 2, *p* = 0.015) (Fig. 3). Strikingly, seminal fluid significantly reduced phagocytosis of both bacteria, but not of latex beads (estimate = 0.0298, SE = 0.210, *z* = 0.142, adjusted *p* = 0.8870). *E. coli* was ∼2.2× more likely to be phagocytised by MSL cells in the control medium than in seminal fluid (BH-adjusted pairwise comparisons: estimate = -0.795, SE = 0.217, *z* = -3.664, adjusted *p* = 0.0002) and *S. aureus* was ∼2.1× more likely to be phagocytised by MSL cells in the control medium than in seminal fluid (estimate = -0.755, SE = 0.207, *z* = -0.645, adjusted *p* = 0.0003) (Fig. 3).

### High-throughput quantification of seminal fluid effects on phagocytosis

*Phagocytosis of sperm without bacteria present*. Sperm phagocytosis was reduced by ∼ 5 percentage points in the presence of seminal fluid (median 19.01 % IQR 17.30 – 23.38, 95 % CI [16.6, 28.7]) compared to control medium (LRF) (median 24.61 % (IQR 23.34 – 33.15, 95 % CI [23.2, 37.4]) (Fig. 4; beta-distributed GLMM with logit link: *χ*^2^ = 9.113, *df* = 1, *p* = 0.0025, see also Supplementary Table S3).

#### Phagocytosis of sperm with bacteria present

Both bacteria species strongly reduced sperm phagocytosis regardless of the presence of seminal fluid (compare Fig. 4 versus Fig. 5A, B): *E. coli* reduced sperm phagocytosis by roughly 96 % in the control medium compared to 95 % in seminal fluid. *S. aureus* reduced sperm phagocytosis by around 98 % in the control medium and 99 % in seminal fluid. Thus, the small effect of seminal fluid on sperm phagocytosis was not visible in the presence of bacteria (Fig. 5 A, B; beta-distributed GLMM with logit link: treatment: *E. coli*: *χ*² = 0.780, *df* = 1, *p* = 0.3773; *S. aureus*: *χ*² = 0.683, *df* = 1, *p* = 0.4086).

In both sperm + bacteria combinations, sperm phagocytosis was significantly lower than bacteria phagocytosis (Fig. 5 A, B; beta-distributed GLMM with logit link: sperm + *E. coli*: *χ*² = 544.821, *df* = 2, *p* < 0.0001; sperm + *S. aureus*: *χ*² = 510.881, *df* = 2, *p* < 0.0001). The seminal fluid effect on phagocytosis was dependent on target type (Fig. 5 A; beta-distributed GLMM with logit link: target x treatment: sperm + *E. coli*: *χ*² = 13.21, df = 2, *p* = 0.0014; sperm + *S. aureus*: *χ*² = 0.314, df = 2, *p* = 0.8545) but *post hoc* pairwise comparisons did not reveal further details (BH-adjusted pairwise comparisons: *E. coli*: estimate = 0.040, SE = 0.312, *z* = 0.128, adjusted *p* = 0.8983; *S. aureus*: estimate = 0.467, SE = 0.325, *z* = 1.439, adjusted *p* = 0.1502).

Vice versa when sperm were present, bacterial phagocytosis was reduced by seminal fluid for both bacterial species (Fig. 5A, B; BH-adjusted pairwise comparisons LRF vs. SF: *E. coli*: estimate = 1.472, SE = 0.300, *z* = 4.898, adjusted *p* < 0.0001; *S. aureus*: estimate = 0.540, SE = 0.069, *z* = 7.855, adjusted p < 0.0001). Specifically, in the presence of sperm, *E. coli* had 77 %, and *S. aureus* 42 % higher odds of being phagocytised in the control medium (LRF) compared with seminal fluid (SF) (*E. coli*: OR = 4.36, 95 % CI [2.42, 7.85]; *S. aureus*: OR = 1.72, 95 % CI [1.50, 1.97]). Finally, a much larger proportion of MSL cells phagocytised *E. coli* (83.1 %) than sperm (1.2 %) (*E. coli* vs. sperm: estimate = 1.432, SE = 0.433, z = 3.308, adjusted *p* = 0.0028). Only a small proportion of MSL cells that ingested *E. coli* also ingested sperm (double positive vs. *E. coli*: estimate = -1.224, SE = 0.411, *z* = -2.976, *p* = 0.0044), whereas most MSL cells that ingested sperm also ingested *E. coli* (double positive vs. sperm: estimate = 0.208, SE = 0.420, *z* = 0.496, adjusted *p* = 0.6199). None of these contrasts differed for the sperm + *S. aureus* combination (for all BH-adjusted pairwise comparisons *p* > 0.05).

#### Simultaneous phagocytosis of E. coli and S. aureus by MSL cells

When presenting the Gram-negative *E. coli* and Gram-positive *S. aureus* at the same concentrations simultaneously, phagocytosis differed between bacteria species and with seminal fluid presence (Fig. 5C; Beta-distributed GLMM with logit link: target x treatment: *χ²* = 12.219, df = 2, *p* < 0.0022). Seminal fluid significantly reduced phagocytosis overall (Beta-distributed GLMM with logit link: treatment: *χ²* = 5.161, df = 1, *p* < 0.0230) and for each bacterial species separately (Fig. 5C; BH-adjusted pairwise comparisons LRF vs. SF: *E. coli*: estimate = 0.831, SE = 0.103, *z* = 8.086, adjusted *p* < 0.0001; *S. aureus*: estimate = 0.280, SE = 0.148, z = 1.889, adjusted p = 0.0589). Specifically, *E. coli* had 56 % higher odds and *S. aureus* 24 % higher odds of being phagocytised in the control medium (LRF) compared with seminal fluid (*E. coli*: OR = 2.30, 95 % CI [1.88, 2.81]; *S. aureus*: OR = 1.32, 95 % CI [0.99, 1.77]). Interestingly, phagocytosis of both bacterial species by the same MSL cell was lower in seminal fluid than in the control medium (BH-adjusted pairwise comparisons LRF vs. SF: *E. coli*: estimate = 0.351, SE = 0.155, *z* = 2.272, adjusted *p* = 0.0231), meaning that both species ending up in the same MSL cell had 30 % lower odds in the control medium than in the seminal fluid (double positive: OR = 1.42, 95 % CI [1.04, 1.92]).

Phagocytosis differed between bacterial targets (Beta-distributed GLMM with logit link: target, *χ²* = 682.635, df = 2, *p* < 0.0001), being higher for *E. coli* than *S. aureus* (Fig. 5C; estimate = 0.551, SE = 0.180, *z* = 3.055, adjusted *p* = 0.0067). Only a small proportion of MSL cells that ingested *E. coli* also ingested *S. aureus* (double positive vs. *E. coli*: estimate = -0.480, SE = 0.186, *z* = -2.584, *p* = 0.0147), whereas most MSL cells that ingested *S. aureus* also ingested *E. coli* (double positive vs. *S. aureus*: estimate = 0.071, SE = 0.214, *z* = 0.334, adjusted *p* = 0.7386). *n* = 8 paired samples were analysed. Both targets were offered in the same concentration, and mean 66 % (LRF) and 48 % (SF) of the MSL cells phagocytised *E. coli* while 13% (LRF) and 11 % (SF) phagocytised *S. aureus*. That would result in an expected 9 % (LRF) and 5 % (SF) MSL cells that contain both targets if phagocytosis is completely random. We measured 12% (LRF) and 9 % (SF) double positive MSL cells, a higher percentage than expected by chance.

### *In vivo E. coli* challenge of the mesospermalege does not alter sperm migration success

Mating status, immune challenge, and seminal conceptacle position significantly affected sperm storage volume (F(7,92) = 12.041, *p* < 0.0001). The mating-related increase in the volume of both female seminal conceptacles compared to virgin seminal conceptacles was the same for all treatments (Fig. 6A; see Tukey pairwise comparisons in Supplementary Table S6). However, the volume of sperm that had arrived in the seminal conceptacles differed between left and right in *E. coli* challenged, mated females (Fig. 6; see Tukey pairwise comparison in Supplementary Table S6).

**Figure 6:**
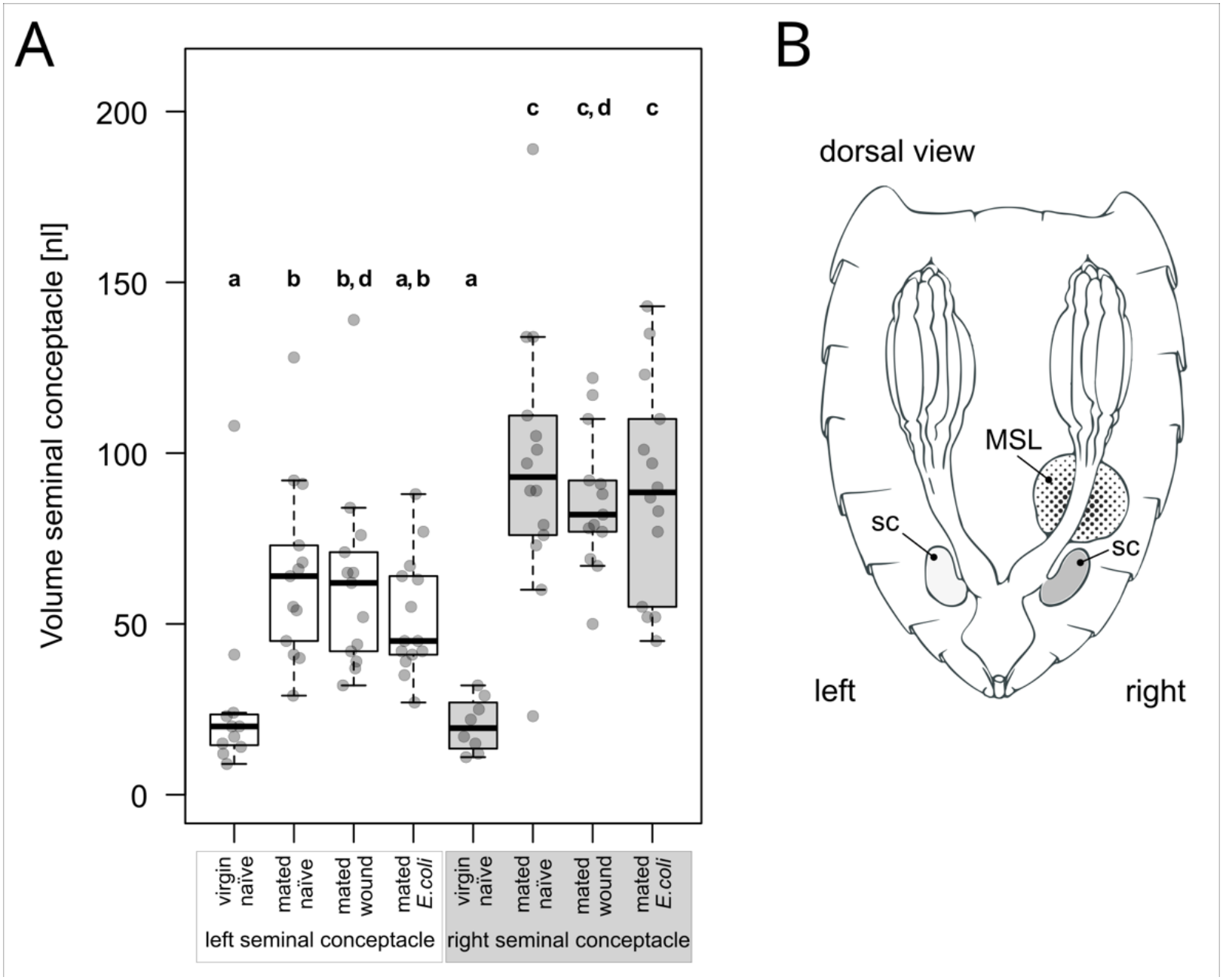
Seminal conceptacle volume is not affected by local immune challenge. Virgin females were either left untreated (naïve) or pricked before mating with a sterile needle dipped in 0.9 % NaCl saline (wound) or heat-killed *E. coli* K-12 D31. The volumes of the left and right seminal conceptacles (SCs) were analysed separately. The left SC is farther from the mesospermalege (MSL; white boxes in A), whereas the right SC is closer to the MSL (grey boxes in A); their positions are shown schematically in B. SC volume differed between virgin and mated females, but not among mated naive, mated wound, and mated *E. coli*-challenged females. A left-right positional difference occurred only after *E. coli* challenge. Groups sharing lowercase letters did not differ significantly. Sample sizes: virgin naïve: left/right SC n = 11/8; mated naïve: 13/14; mated wound: 13/13; and mated *E. coli*-challenged: 14/14. Boxplots show medians, IQRs, whiskers to 1.5xIQR, and individual observations (grey circles). The schematic in B was modified from an unpublished drawing by Christian Massino. Abbreviations: MSL, mesospermalege; SC, seminal conceptacle.

## Discussion

With our phagocytosis model we established at least three aspects important to understand innate reproductive immunity. i) We demonstrated a dynamic immunological filter in innate systems - the MSL prioritised microbial clearance over sperm phagocytosis. This was true in individual as well as simultaneous settings. ii) We found that seminal fluid modulates this immune response against bacteria, but not against inert latex beads, showing the seminal fluid is a true immunosuppressor rather than a broadband suppressor of immune cell function. iii) MSL cells demonstrate limited target selectivity, phagocytising both Gram-negative and Gram-positive bacteria and sperm simultaneously. However, despite this capacity for multi-target engulfment, both bacterial species still reduced sperm phagocytosis. Clearly, the MSL contributes directly to innate immune defence and reproduction, thereby sharing several similarities with the mammalian uterus. Innate immune cells reside in the uterus (Lee *et al*., 2015, Wira *et al*., 2005), and the uterus epithelium itself can sense infections and mount innate immune responses (Turner *et al*., 2012). Evolutionary theory predicts that both males and microbes may be under selection to avoid female immune responses, including how microbes affect sperm that then affect female immune responses (Schmid-Hempel, 2021). Importantly, the MSL allowed us to experimentally separate male, female, and microbial effects on reproductive immunity more easily than for uterus systems. To provide a starting point for a framework for mechanistic and evolutionary investigations we discuss our three main results below.

### The MSL as a dynamic immunological filter

Mating modulates female immunity by inducing and changing the transcription of immune-related genes, cellular and humoral immune activity, and even immune cell differentiation (reviewed in Morrow and Innocenti, 2012; Lawniczak *et al*., 2007; Nanfack-Minkeu and Sirot, 2022; Oku *et al*., 2019; Short *et al*., 2012; Wigby *et al*., 2019) but many of these well-studied responses show little evidence for a differentially regulated response (Rolff and Siva-Jothy, 2002; Short *et al*., 2012; Peng *et al*., 2005).

We found that phagocytosis differed by target type and, in some cases, depended on whether targets were presented individually or in combination, suggesting both a broad phagocytic capacity but also some selective uptake of different targets. Comparing *E. coli*, *S. aureus* and *E. coli* + *S. aureus* containing cells suggests MSL phagocytosis was consistent with non-random uptake. More cells phagocytised both targets than expected by chance. Future studies will have to test directly whether the few cells phagocytising *S. aureus* alone are truly incapable of *E. coli* uptake. Revealing such target specificity will also help us to identify the mechanism, if any, for fine-tuned immune responses that efficiently eliminate pathogens while sparing gametes.

We also found that mating and mating-related wounding transiently suppressed MSL phagocytosis, which reaches its lowest level 2 h after treatment and recovers to unmated female levels by 16 h around the proposed period of sperm clearance. This suggests that mating and traumatic insemination modulate cellular immunity: early suppression may protect reproductively important sperm from clearance, while later recovery may remove residual sperm and pathogens. Humoral defence might be supported by male-derived lysozyme-like activity (Otti *et al*., 2009, 2013), although its duration is unknown. Consistent with a time-limited response, immune and ejaculate-processing genes in the mesospermalege peak in expression 6 h after mating and return to baseline by 24 h (Martens *et al*., 2026).

We found that up to 52 % of the offered sperm are phagocytised and thereby provide a fundamental innate immune mechanism. Currently known molecular mechanisms of previous work on sperm phagocytosis concern systems with adaptive immunity and include rabbit and human macrophages, mouse cumulus cells, and buffalo neutrophils (Bedford, 1965; Muscato *et al*., 1982; Oren-Benaroya *et al*., 2007; Yang *et al*., 2011; Yousef *et al*., 2019). Moreover, this clearance has been linked to the removal of damaged or post-capacitated sperm, which might otherwise promote inflammation (Bedford, 1965; Eisenbach, 2003). Early studies found phagocytosis of sperm by polymorphonuclear leukocytes in the rabbit uterus (Bedford, 1965) as well as by peritoneal macrophages in the human (Muscato *et al.,* 1982). Yang *et al*. (2011) identified class-B scavenger receptor CD36-mediated uptake of apoptotic sperm by cumulus cells in the mouse as another site of sperm removal in the female (Yang *et al*., 2011), providing a molecular mechanism for sperm clearance. Sperm removal in female invertebrates is largely unexplored. Future research should identify how the surface pattern of phagocytised and non-phagocytised sperm differs. This would be particularly needed for the hypothesis that female immune responses target sperm from non-preferred males (‘cryptic female choice’ (Eberhard, 1996)).

We found clear evidence for sperm phagocytosis in an innate system: it decreased when *E. coli* and *S. aureus* were presented with sperm, compared to sperm alone. This response may be adaptive if bacteria present a greater danger to females than undesired sperm phenotypes. Alternatively, bacteria may simply be easier phagocytosis targets because of their smaller size or MSL cells may present more bacteria-specific PRRs. Our data hint towards the latter, alternative explanations because an adaptive response would require a fitness benefit. However, our bacterial challenge did not show such fitness benefit as it did not alter the amount of sperm arriving in the storage organs. We are aware that this suggestion is based on the unlikely situation (see Bartonička et al., 2023) that females mate only once. Adaptations of the ejaculate to microbes – shown for our very study species (Otti *et al*., 2025) will also alter the predicted outcomes of sperm-microbe interactions. Future research will benefit from identifying the surface pattern of phagocytised and non-phagocytised sperm. This would be particularly needed for the hypothesis that female immune responses target sperm from non-preferred males (‘cryptic female choice’ (Eberhard, 1996)).

### Seminal fluid as a true immunomodulator

In mammals, seminal fluid modulates female reproductive immunity and its responses. The ejaculate triggers an initial proinflammatory response with strong leukocyte recruitment (reviewed in Schjenken and Robertson, 2020) and an induction of cytokines (Schjenken *et al.,* 2021). Seminal fluid also decreases sperm phagocytosis by female immune cells (Strzemienski, 1989; Troedsson *et al.,* 2005). Seminal fluid reduces *E. coli* uptake and reactive oxygen species production by neutrophils and monocytes in humans (Binks and Pockley, 1999). More specific effects have been described for prostasomes, which can inhibit phagocytosis by human neutrophils and influence T-cell differentiation (Kelly *et al*., 1991; Skibinski *et al*., 1992; Zhang *et al*., 2024). Our data now show such seminal fluid-mediated suppression of sperm phagocytosis in an insect, i.e. an innate immune system. This observation opens the testable possibility that the immunomodulatory function of seminal fluid is evolutionarily conserved, perhaps driven by selection on males to suppress female sperm phagocytosis to enhance their reproductive success. The mechanisms of this modulation remain unknown but possible mechanisms include altered gene expression, biochemical or physical changes of target and/or immune cell surfaces, and biochemical changes of cellular functions like motility.

After ejaculation, sperm encounter immune defences in the female reproductive tract, where immune- or reproduction-associated cells can remove them, such as rabbit and human macrophages, mouse cumulus cells, and buffalo neutrophils (Bedford, 1965; Muscato *et al*., 1982; Oren-Benaroya *et al*., 2007; Yang *et al*., 2011; Yousef *et al*., 2019). This clearance has been linked to the removal of damaged or post-capacitated sperm, which might otherwise promote inflammation (Bedford, 1965; Eisenbach, 2003).In bed bugs, gene expression of the MSL is drastically altered by mating (Martens *et al*., 2026), but these changes may be too slow to explain the immediate immunomodulatory effect of the bed bug seminal fluid. Rather, rapid physical effects may contribute, such as changing electric charges on the surface of phagocytes or targets, a phagocytosis receptor blocking effect, or inhibition of motor proteins or cytoskeletal formation of the phagocytes. Bacterial phagocytosis was effectively inhibited when actin polymerisation of MSL cells was blocked with Cytochalasin D (Supplementary Figure SD2), suggesting that seminal fluid displays an effectiveness similar to that of a well-characterised phagocytosis inhibitor (Mimura and Asano, 1976; May *et al*., 1998). Some of these candidate traits, however, are somewhat less likely because they would predict an inhibition of the phagocytosis also of inert particles, which we did not find in our assay on latex bead uptake.

Taken together, immune regulation of sperm clearance and its modulation by mating and seminal fluid may influence reproductive success, cryptic female choice, and reproductive health and require considering sperm, seminal fluid, microbes, and female immunity as an integrated system.

### The mesospermalege: a mechanistic model towards understanding innate reproductive immunity

The MSL has humoral immune activity, including lysozyme-like activity, and undergoes fine-tuned changes in gene expression after mating (Bellinvia *et al*., 2020c; Siva-Jothy *et al*., 2019; Martens *et al*., 2026). Our demonstration of phagocytosis adds a cellular component to this innate immune function. Alongside receiving, processing, and storing sperm short-term (Abraham, 1934; Carayon, 1966; Davis, 1956, 1965; Rao and Davis, 1969; Martens *et al*., 2026), the MSL contributes to wound sealing and healing and to bacterial neutralisation (Michels *et al*., 2015; Reinhardt *et al*., 2003; Morrow and Arnqvist, 2003). Its immune activity is therefore closely linked to its reproductive role.

In vertebrates, reproductive immunity involves both innate and adaptive mechanisms. Mammalian sperm are protected from immune recognition in the testes by the blood-testis barrier, immunomodulatory Sertoli and Leydig cells, and the delayed expression of some antigens (Meinhardt and Hedger, 2011; Wang *et al*., 2026). This protection is lost when sperm enter the female reproductive tract, where they encounter the female immune system. The mammalian uterus must tolerate viable sperm, remove aberrant sperm and eliminate pathogens. These functions are identical to the functions of the MSL, with the difference that the MSL concentrates these interactions on a minute confined space. We think these parallels in mechanisms and function position the MSL as a tractable model for investigating the role of innate immunity and male immune modulation via seminal fluid in reproduction. Experiments on innate reproductive immunity in this system may help generate questions and probably even answer questions relevant to mammalian reproductive biology and fertility, without implying that the underlying mechanisms are identical.

## Funding

This work was funded by the DFG grant number RE 1666/11-1.

## Acknowledgements

We thank Christian Massino, Martin Garlovsky, and David Flores-Benitez for constructive discussions and input, and Michael Siva-Jothy for sharing his expertise on MSL primary culture and phagocytosis. We are grateful to Gabriela Michel for practical and theoretical help with flow cytometry and for laboratory work at ForMed, to Christin Froschauer for practical help in the laboratory at TUDAZ, and to Sharath Kavungal for developing ideas and primary culture protocols. We thank Adam Dobson for critically reading the manuscript draft and providing valuable feedback to improve its rigour and quality. We also thank Stefanie Schirmeier for providing access to the S2-DGRC cells (from the Institute of Integrative Cell Biology and Physiology, WMU Münster; originally obtained from the Drosophila Genomics Resource Center, NIH Grant 2P40OD010949).

## AUTHOR CONTRIBUTIONS

Conceptualisation: CVB, OO, KR, YVB

Data curation: OO

Formal analysis: YVB, OO, CVB, GD

Funding acquisition: CVB, OO, KR

Investigation: CVB, OO, YVB, MS, GD, OW, SB

Methodology: CVB, OO, YVB, MS

Project administration: CVB, OO, KR, MS

Resources: OO, KR, MS

Software:

Supervision: CVB, YVB, OO, KR

Validation: CVB

Visualization: CVB, YVB, OW, OO

Writing – original draft preparation: CVB, OO, YVB

Writing – review and editing: CVB, YVB, OO, MS, KR, SB, OW, GD

Abbreviations

CLSM, confocal laser scanning microscopy

FBS, foetal bovine serum

FSC, forward scatter

LRF, low retention fluid

MSL, mesospermalege

PBS, phosphate buffered saline

SSC, side scatter

## Notes

### Competing Interest Statement

The authors have declared no competing interest.

