## Supplementary Data Suppl. Figs. SD1-SD6 for "Innate reproductive immunity: Mating and microbes modulate sperm phagocytosis"

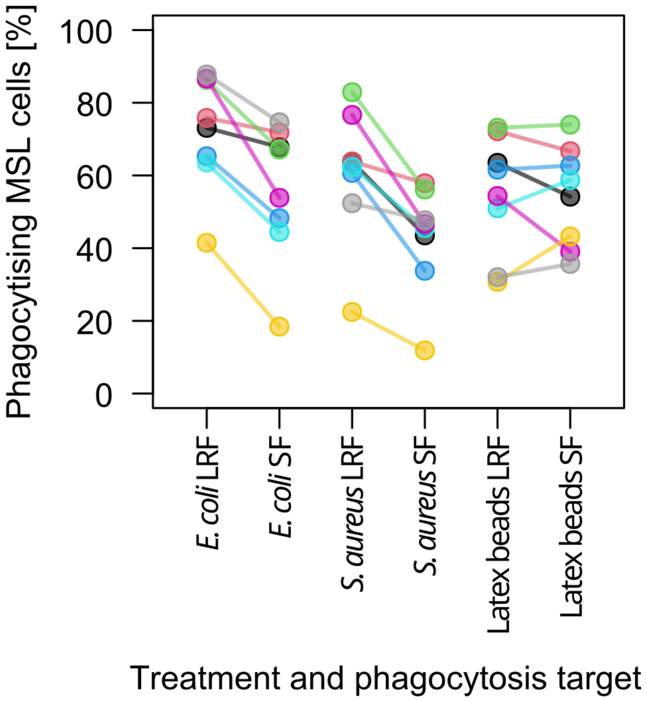


**Figure SD 1: Additional visualisation of the data shown in Figure 3: Seminal fluid modulates phagocytosis of *E. coli* by mesospermalege cells.** Percentage of MSL single cells containing pHrodo™ signal. MSL cells from single animals were split and cultured in LRF supplemented with seminal fluid from males of the same population (F4) or without seminal fluid. Less MSL cells contained the bacterial targets *E. coli* pHrodo™ Green, and *S. aureus* pHrodo™ Green, respectively, in presence of seminal fluid (*E. coli* LRF, *S. aureus* LRF) in each paired sample (Replicate, same colour indicates same animal). The inert Protonex™ 500 coupled synthetic latex beads exhibit a different picture, in five of eight cases, seminal fluid increased the percentage of latex beads containing MSL cells, while in three cases a decrease was observed. **Abbreviations:** LRF, low retention fluid (cell culture medium); SF, seminal fluid.

#### Phagocytosis inhibitor Controls

We tested the influence of different biotic and abiotic factors on phagocytosis performance of MSL cells, and seminal fluid in $n = 3$ replicates. *E. coli* pHrodo™ Red and sperm pHrodo™ Green uptake was analysed for (1) MSL cells in LRF cooled on ice during the whole incubation time, (2) MSL cells in LRF containing 10 µM Cytochalasin D (Thermo Fisher Scientific, Waltham, USA) to inhibit actin polymerisation, (3) cell suspension containing 4.3% (v/v) freshly collected seminal fluid (pooled from $n = 30$ virgin males) that was isolated immediately before onset of phagocytosis assay, (4) cell suspension containing 4.3 % (v/v) seminal fluid samples stored at -20 °C for at least three weeks, and (5) MSL cells in LRF without any additives. Each measurement was performed on $n = 3$ biological replicates, where we used paired samples from the same animals for (1) and (2), and paired samples for (3) and (4).

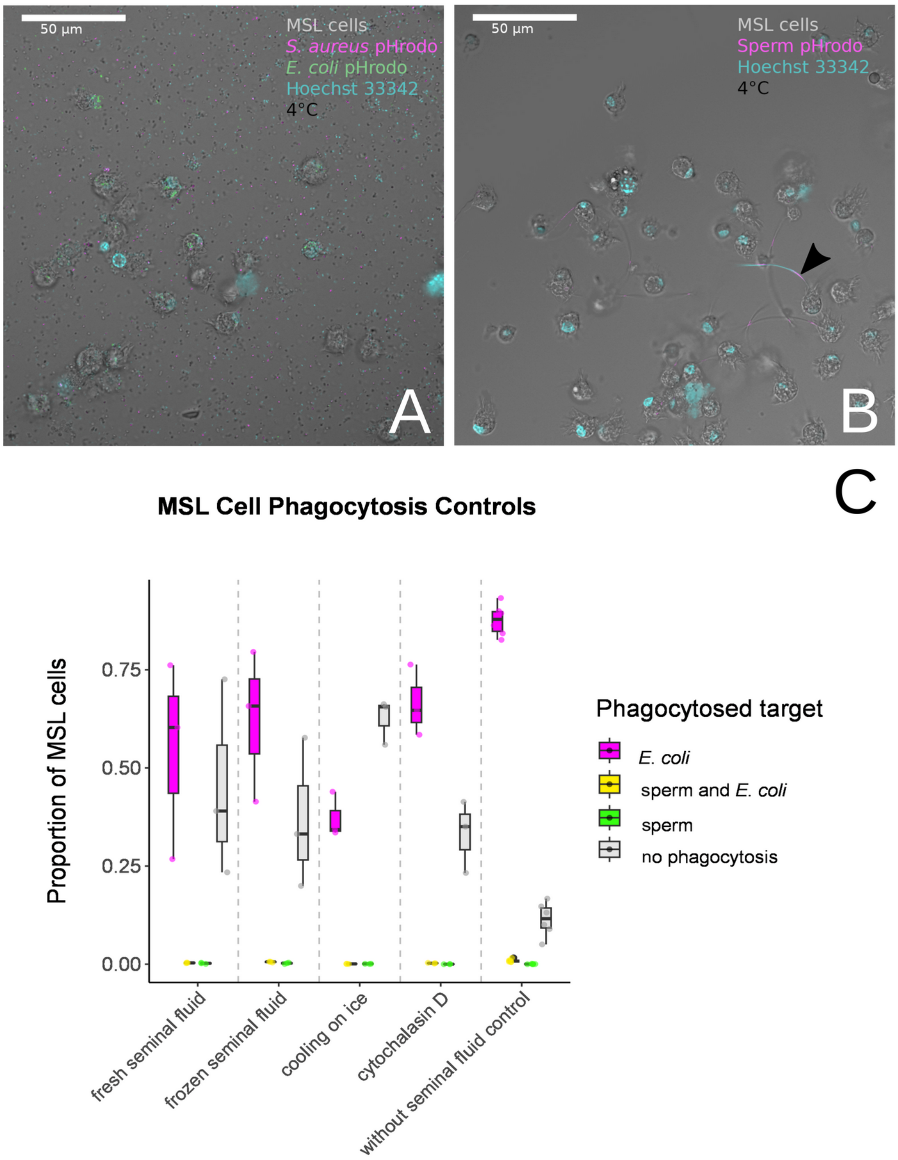


**Figure SD 2: Phagocytosis control experiments. A,B:** Incubation at 4 °C did not fully inhibit phagocytosis of bacteria (A) or sperm (B). **C:** Flow cytometry of split samples. Sample pair 1: *fresh*

*seminal fluid,* freshly collected seminal fluid was added to 4.3 % (v/v) prior to phagocytosis assay; and *frozen seminal fluid*, seminal fluid stored at -20 °C was added to 4.3 % (v/v) prior to phagocytosis assay. Sample pair 2: *cooling on ice*, MSL cells stayed on ice during co-incubation with phagocytosis targets; *CytochalasinD*, 10 µM Cytochalasin D was added prior to phagocytosis assay.

#### Optimisation of *in vitro* phagocytosis assays using pHrodo™ and Protonex™ pH-sensitive fluorochromes

We optimised incubation times for pHrodo™ and Protonex™ coupled phagocytosis targets using both fluorescence microscopy and flow cytometry. In each approach, fluorescence from phagocytised particles reached maximum intensity after about 4 h of incubation in the dark (room temperature on a rolling shaker for flow cytometry; 26 °C for live imaging). Longer incubations (5–6 h) produced slightly more intense fluorescence signals but were avoided because cell viability declined and the proportion of phagocytosing cells did not increase (data not shown).

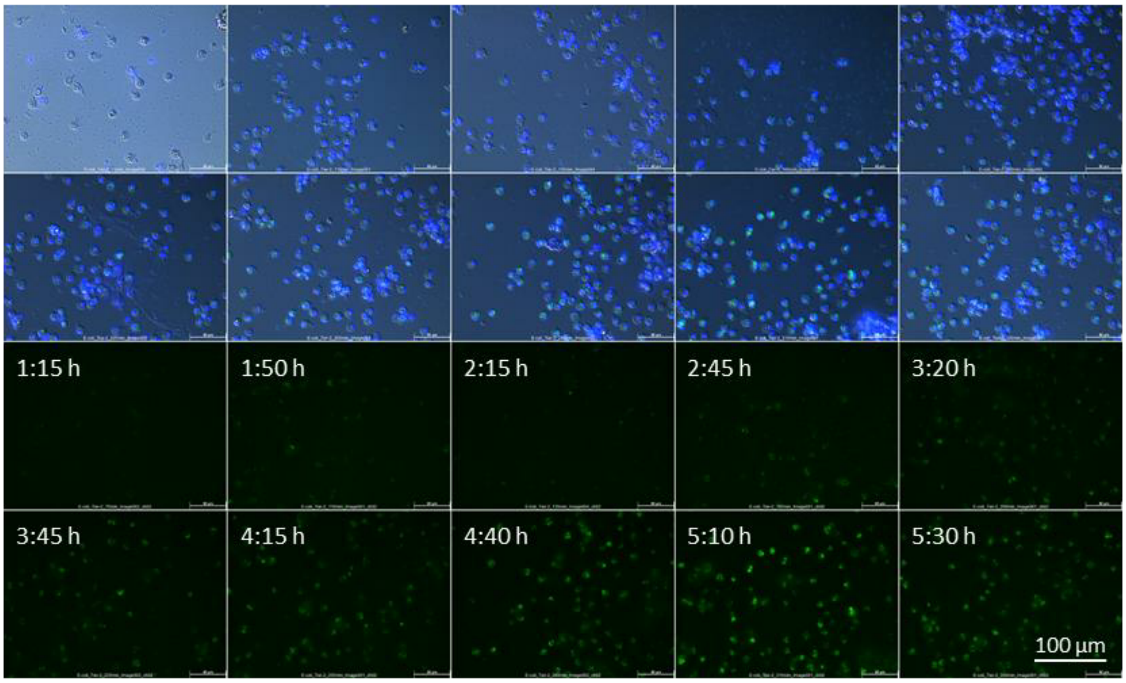


**Figure SD 3: *E. coli* pHrodo™ Green fluorescence (green, lower panel) in MSL cell primary culture over time.** Upper panel: Merge of corresponding DIC, Hoechst 33342 (blue), and Protonex™ Green 500 (green) signal.

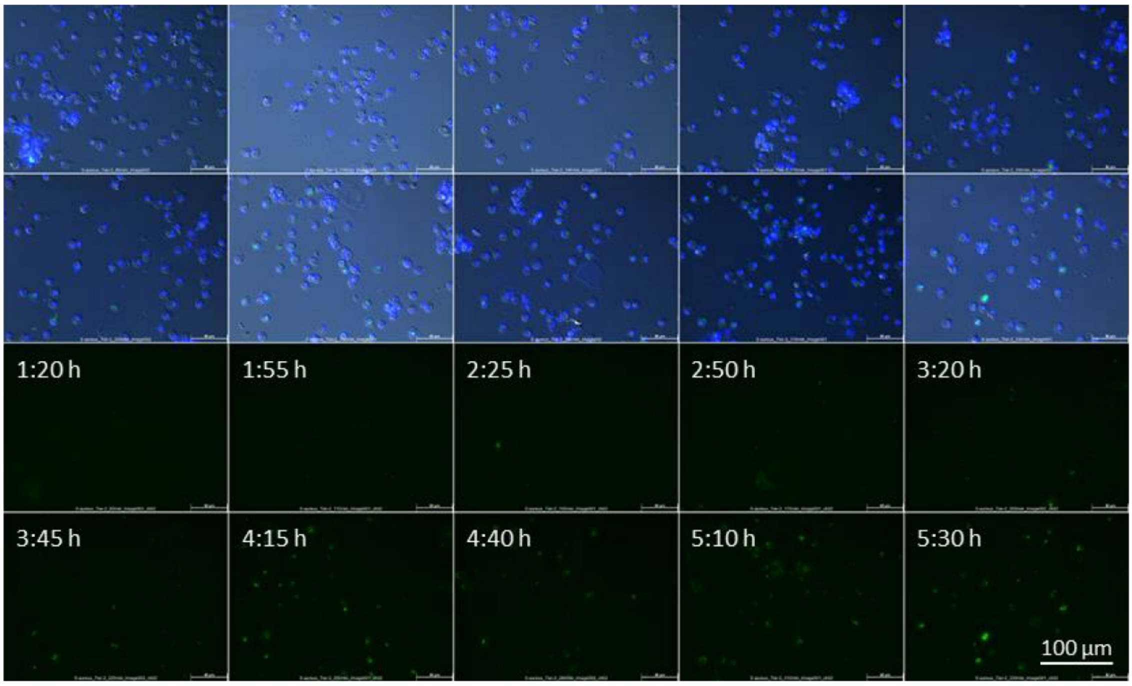


**Figure SD 4: *S. aureus* pHrodo™ Green fluorescence (green, lower panel) in MSL cell primary culture over time.** Upper panel: Merge of corresponding DIC, Hoechst 33342 (blue), and Protonex™ Green 500 (green) signal.

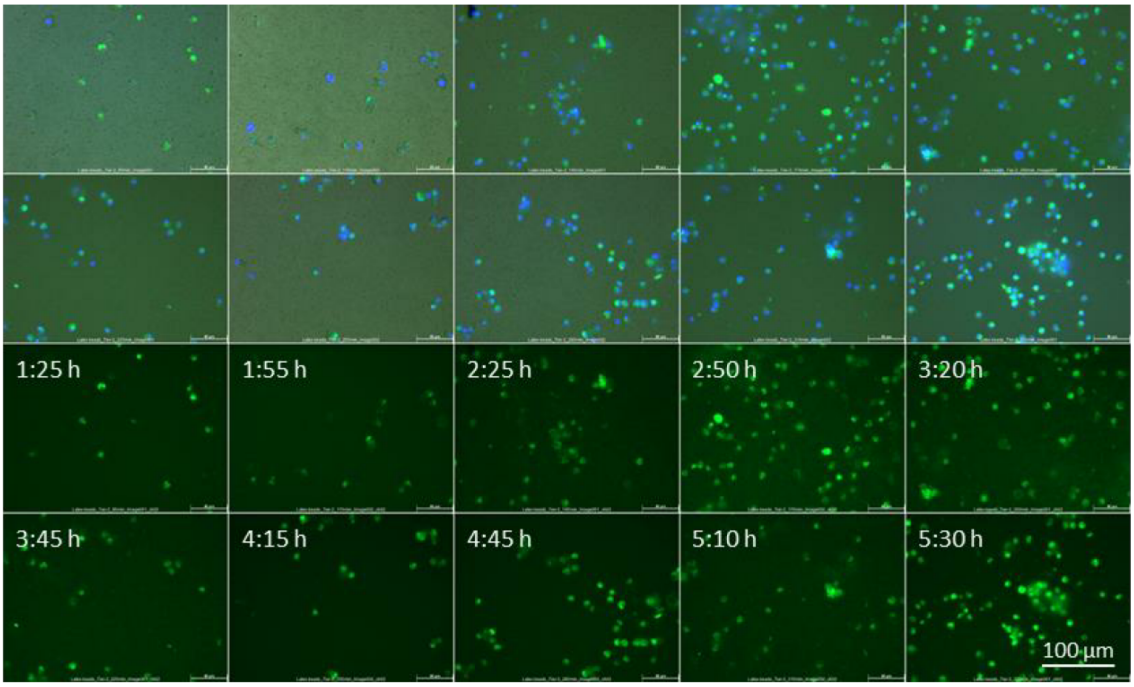


**Figure SD 5: Protonex™ 500 Green labelled latex beads fluorescence (green, lower panel) in MSL cell primary culture over time.** Upper panel: Merge of corresponding DIC, Hoechst 33342 (blue), and Protonex™ Green 500 (green) signal.

### Flow cytometry gating strategy

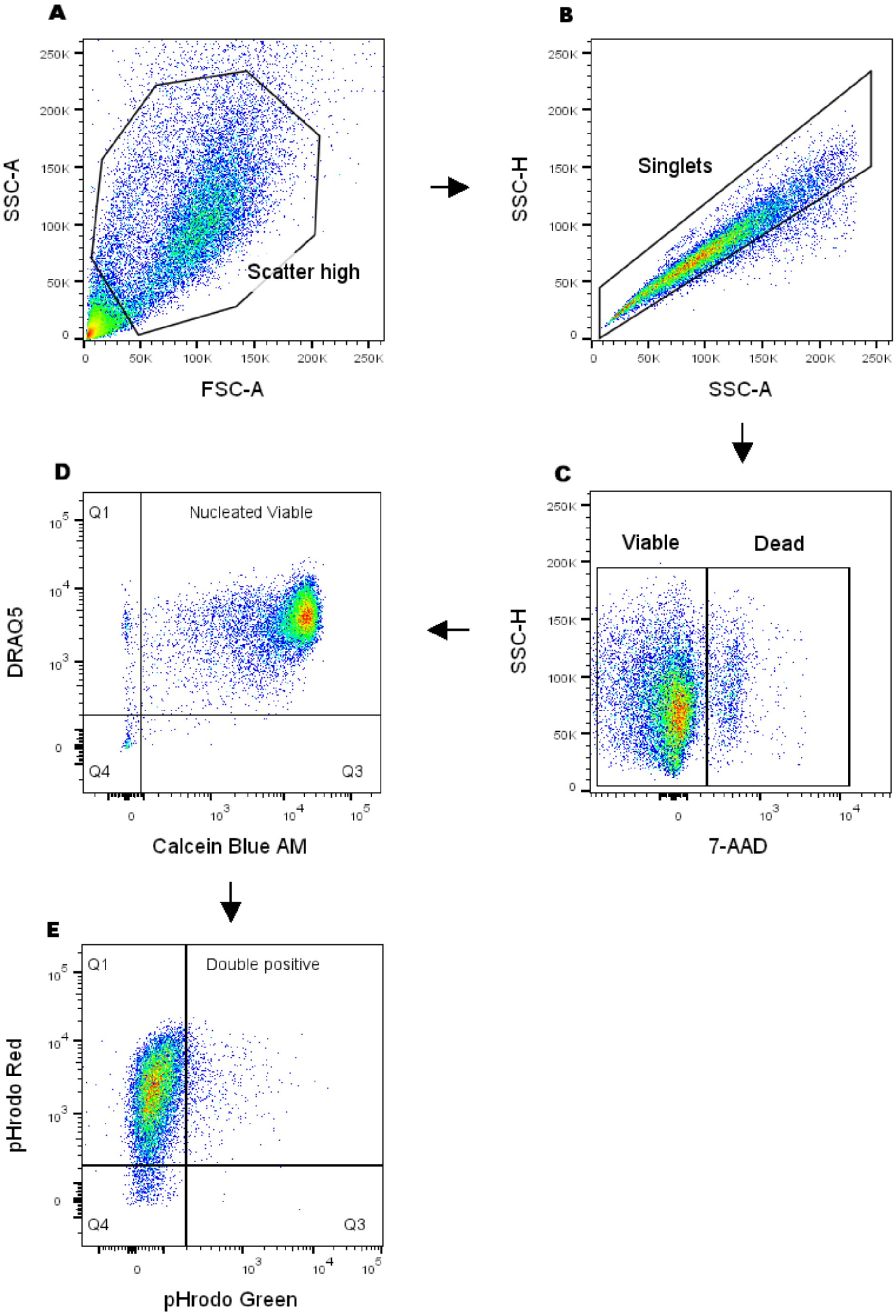


**Figure SD 6: Gating strategy for flow cytometry analysis of MSL cells.** A pool of n = 6 MSLs was co-incubated with pHrodo™ Green labelled sperm and pHrodo™ Red *E. coli*. The sample was analyzed via the FACSymphony S6 Cell Sorter and FlowJo software. A gating strategy for MSL (A, scatter high) single cells (B, singlets) that were viable (C, 7-AAD negative; D, Calcein Blue AM positive) and nucleated (D, DRAQ5 positive) was established. Further gating for pHrodo™ Red and pHrodo™ Green signals (E) allows for distinction of phagocytic cells that endocytosed differently labelled targets. Q1 = pHrodo™ Red signal only, Double positive (DP) = both targets phagocytised, Q3 = pHrodo™ Green signal only, Q4 = no phagocytosis. The gates were fixed in place and the gating strategy was applied to all samples.
