## Supplementary Table S5 for "Innate reproductive immunity: Mating and microbes modulate sperm phagocytosis"

### Flow Panel

| Version | Instrument | Focus on | Organism | Designed for | User | Designed by | Date |
|---|---|---|---|---|---|---|---|
| v1 | Symphony S6 | Phagocytic MSL cells | Cimex | Analysis & Sorting | Dr. von Bredow \| Zoologie | M. Speckmann | Dec 13, 2024 |

FCCF Flow Cytometry Core Facility
JLU Giessen

| **Excitation Laser** | **Ultraviolet 355 nm** | | | | | | | | **Violet 405 nm** | | | | | | | |
|---|---|---|---|---|---|---|---|---|---|---|---|---|---|---|---|---|
| **Longpass Filter** | 370 LP | 410 LP | 490 LP | 550 LP | 600 LP | 630 LP | 690 LP | 770 LP | 410 LP | 505 LP | 550 LP | 595 LP | 635 LP | 685 LP | 735 LP | 770 LP |
| **Bandpass Filter** | 379/28 BP | 450/50 BP | 515/30 BP | 580/20 BP | 610/20 BP | 670/20 BP | 735/30 BP | 810/40 BP | 431/28 BP<br>450/50 | 525/50 BP | 585/15 BP | 605/40 BP | 677/20 BP | 710/50 BP | 750/30 BP | 810/40 BP |
| **Channel Name** | BUV395 | DAPI | BUV496 | BUV563 | BUV615 | BUV661 | BUV737 | BUV805 | BV421 | BV480 | BV570 | BV605 | BV650 | BV711 | BV750 | BV786 |
| **Fluorochrome** | | **Calcein Blue** | | | | | | | | | | | | | | |
| **Marker** | | Viability | | | | | | | | | | | | | | |
| Dilution | | | | | | | | | | | | | | | | |
| PMT Voltage | | | | | | | | | | | | | | | | |
| Signal Intensity | | | | | | | | | | | | | | | | |
| Clone | | | | | | | | | | | | | | | | |
| Cat # | | | | | | | | | | | | | | | | |
| Function | | | | | | | | | | | | | | | | |
| Manufacturer | | | | | | | | | | | | | | | | |

| **Excitation Laser** | **Blue 488 nm** | | | | | | | **Yellow Green 561 nm** | | | | | **Red 637 nm** | | |
|---|---|---|---|---|---|---|---|---|---|---|---|---|---|---|---|
| **Longpass Filter** | | 505 LP | 600 LP | 635 LP | 685 LP | 735 LP | 770 LP | 570 LP | 600 LP | 635 LP | 690 LP | 750 LP | 655 LP | 690 LP | 750 LP |
| **Bandpass Filter** | 488/10 BP | 530/30 BP | 610/20 BP | 670/30 BP | 710/50 BP | 750/30 BP | 810/40 BP | 586/15 BP | 610/20 BP | 670/30 BP | 710/50 BP | 780/60 BP | 670/30 BP | 730/45 BP | 780/60 BP |
| **Channel Name** | SSC | BB515 | BB630 | BB660 | BB700 | BB755 | BB790 | PE | PE-CF594 | PE-Cy5 | PE-Cy55 | PE-Cy7 | APC | APC-R700 | APC-H7 |
| **Fluorochrome** | **SSC** | **pHrodo Green** | | | | | | **pHrodo Red** | | **7-AAD** | | | | **DRAQ5** | |
| **Marker** | SSC | Phagocytosis<br>*E. coli* | | | | | | Phagocytosis<br>*S. aureus* | | Dead | | | | dsDNA | |
| Dilution | | | | | | | | | | | | | | | |
| PMT Voltage | | | | | | | | | | | | | | | |
| Signal Intensity | | | | | | | | | | | | | | | |
| Clone | | | | | | | | | | | | | | | |
| Cat # | | | | | | | | | | | | | | | |
| Function | | | | | | | | | | | | | | | |
| Manufacturer | | | | | | | | | | | | | | | |

Verified
Optimizable
Does not work

Lineage Marker

Analysis Marker
