## Supplementary Tables S6 and S7 for "Innate reproductive immunity: Mating and microbes modulate sperm phagocytosis"

**Supplementary Table S6** Phagocytosis of bacteria and inert beads following mating and simulated mating-related wounding. Phagocytosis was assayed using *E. coli*, *S. aureus*, and inert latex beads as targets. For each target, we fitted a separate linear regression model and estimated pairwise contrasts among experimental groups using the emmeans package. The table reports all pairwise comparisons, with $p$-values adjusted for multiple testing using Tukey’s method.

| Contrast | Estimate | SE | df | $t$ | Adjusted $p$ |
| --- | ---: | ---: | ---: | ---: | ---: |
| *E. coli*-containing MSL cells | | | | | |
| virgin – wound 2h | 4.495 | 4.53 | 34 | 0.993 | 0.8565 |
| virgin – wound 16h | -2.078 | 4.53 | 34 | -0.459 | 0.9904 |
| virgin – mated 2h | 4.519 | 4.53 | 34 | 0.999 | 0.8542 |
| virgin – mated 16h | -5.845 | 4.68 | 34 | -1.248 | 0.7239 |
| wound 2h – wound 16h | -6.573 | 4.53 | 34 | -1.452 | 0.5993 |
| wound 2h -mated 2h | 0.024 | 4.53 | 34 | 0.005 | 1.0000 |
| wound 2h – mated 16h | -10.340 | 4.68 | 34 | -2.207 | 0.2015 |
| wound 16h – mated 2h | 6.596 | 4.53 | 34 | 1.458 | 0.5960 |
| wound 16h mated 16h | -3.768 | 4.68 | 34 | -0.804 | 0.9275 |
| mated 2h – mated 16h | -10.364 | 4.68 | 34 | -2.212 | 0.1996 |
| *S. aureus*-containing MSL cells | | | | | |
| virgin – wound 2h | 9.440 | 6.85 | 34 | 1.378 | 0.6456 |
| virgin – wound 16h | -4.460 | 6.85 | 34 | -0.651 | 0.9652 |
| virgin – mated 2h | 6.140 | 6.85 | 34 | 0.896 | 0.8964 |
| virgin – mated 16h | -6.980 | 7.09 | 34 | -0.985 | 0.8602 |
| wound 2h – wound 16h | -13.900 | 6.85 | 34 | -2.029 | 0.2744 |
| wound 2h -mated 2h | -3.300 | 6.85 | 34 | -0.482 | 0.9885 |
| wound 2h – mated 16h | -16.420 | 7.09 | 34 | -2.316 | 0.1647 |
| wound 16h – mated 2h | 10.600 | 6.85 | 34 | 1.547 | 0.5402 |
| wound 16h mated 16h | -2.520 | 7.09 | 34 | -0.356 | 0.9964 |
| mated 2h – mated 16h | -13.120 | 7.09 | 34 | -1.851 | 0.3627 |
| *Latex bead*-containing MSL cells | | | | | |
| virgin – wound 2h | 17.290 | 7.58 | 34 | 2.28 | 0.1762 |
| virgin – wound 16h | -4.070 | 7.58 | 34 | -0.537 | 0.9829 |
| virgin – mated 2h | 1.040 | 7.58 | 34 | 0.138 | 0.9999 |
| virgin – mated 16h | -11.480 | 7.85 | 34 | -1.464 | 0.5923 |
| wound 2h – wound 16h | -21.350 | 7.58 | 34 | -2.817 | 0.0577 |
| wound 2h -mated 2h | -16.240 | 7.58 | 34 | 2.143 | 0.2262 |
| wound 2h – mated 16h | -28.770 | 7.85 | 34 | -3.666 | **0.0070** |
| wound 16h – mated 2h | 5.110 | 7.58 | 34 | 0.674 | 0.9607 |
| wound 16h mated 16h | -7.420 | 7.85 | 34 | -0.945 | 0.8771 |
| mated 2h – mated 16h | -12.530 | 7.85 | 34 | -1.597 | 0.5097 |

**Supplementary Table S7** *In vivo E. coli* challenge of the mesospermalege does not alter sperm migration success. Virgin females were either left untreated (naive) or pricked before mating (mated) with a sterile needle (wound) or heat-killed *E. coli*. We measured the volumes of the left and right seminal conceptacles (SCs). We fitted a linear regression model with the combined factor of seminal conceptacle position, mating status and immune challenge as a fixed effect and estimated pairwise contrasts among experimental groups using the emmeans package. The table reports all pairwise comparisons, with $p$-values adjusted for multiple testing using Tukey’s method.

| **Contrast** | **Estimate** | **SE** | **df** | ***t*** | **Adjusted *p*** |
| --- | ---: | ---: | ---: | ---: | ---: |
| Left SC comparisons | | | | | |
| naive virgin - mated naive | -37.531 | 11.14 | 92 | -3.369 | **0.0235** |
| naive virgin - mated wound | -34.608 | 11.14 | 92 | -3.106 | **0.0494** |
| naive virgin - mated *E. coli* | -24.597 | 10.96 | 92 | -2.245 | 0.3355 |
| mated naive - mated wound | 2.923 | 10.67 | 92 | 0.274 | 1.0000 |
| mated naive - mated *E. coli* | 12.934 | 10.47 | 92 | 1.235 | 0.9193 |
| mated wound - mated *E. coli* | 10.011 | 10.47 | 92 | 0.956 | 0.9793 |
| Right SC comparisons | | | | | |
| naive virgin - mated naive | -76.768 | 12.05 | 92 | -6.369 | **0.0001** |
| naive virgin - mated wound | -65.933 | 12.22 | 92 | -5.395 | **0.0001** |
| naive virgin - mated *E. coli* | -68.911 | 12.05 | 92 | -5.717 | **0.0001** |
| mated naive - mated wound | 10.835 | 10.47 | 92 | 1.034 | 0.9679 |
| mated naive - mated *E. coli* | 7.857 | 10.28 | 92 | 0.764 | 0.9945 |
| mated wound - mated *E. coli* | -2.978 | 10.47 | 92 | -0.284 | 1.0000 |
| Left vs. right SC comparisons | | | | | |
| left naive virgin - right naive virgin | 7.170 | 12.64 | 92 | 0.567 | 0.9992 |
| left naive virgin - right mated naive | -69.597 | 10.96 | 92 | -6.352 | **0.0001** |
| left naive virgin - right mated wound | -58.762 | 11.14 | 92 | -5.274 | **0.0001** |
| left naive virgin - right mated *E. coli* | -61.740 | 10.96 | 92 | -5.635 | **0.0001** |
| left mated naive - right naive virgin | 44.701 | 12.22 | 92 | 3.658 | **0.0100** |
| left mated naive - right mated naive | -32.065 | 10.47 | 92 | -3.061 | 0.0557 |
| left mated naive - right mated wound | -21.231 | 10.67 | 92 | -1.990 | 0.4940 |
| left mated naive - right mated *E. coli* | -24.209 | 10.47 | 92 | -2.311 | 0.2989 |
| left mated wound - right naive virgin | 41.779 | 12.22 | 92 | 3.419 | **0.0203** |
| left mated wound - right mated naive | -34.989 | 10.47 | 92 | -3.340 | **0.0256** |
| left mated wound - right mated wound | -24.154 | 10.67 | 92 | -2.264 | 0.3245 |
| left mated wound - right mated *E. coli* | -27.132 | 10.47 | 92 | -2.590 | 0.1729 |
| left mated E. coli - right naive virgin | 31.768 | 12.05 | 92 | 2.636 | 0.1567 |
| left mated E. coli - right mated naive | -45.000 | 10.28 | 92 | -4.378 | **0.0008** |
| left mated E. coli - right mated wound | -34.165 | 10.47 | 92 | -3.261 | **0.0321** |
| left mated E. coli - right mated *E. coli* | -37.143 | 10.28 | 92 | -3.614 | **0.0111** |
